# Exometabolite Profiling Reveals Phenylacetate Catabolism in *Haloferax volcanii*

**DOI:** 10.64898/2026.12.07.772022

**Authors:** Chloé Vanden Haute, Alexander N. Volkov, Yannick Gansemans, Filip Van Nieuwerburgh, Matthias C. Letzel, Eveline Peeters, Ulrich Hennecke

**Affiliations:** Research Group of Microbiology, Department of Bioengineering Sciences, Vrije Universiteit Brussel (VUB), Brussels, Belgium; VIB-VUB Center for Structural Biology, Flemish Institute of Biotechnology (VIB), Brussels, Belgium; Jean Jeener NMR Centre, Vrije Universiteit Brussel (VUB), Brussels, Belgium; Laboratory of Pharmaceutical Biotechnology, Faculty of Pharmaceutical Sciences, Ghent University, Ghent, Belgium; Organisch-Chemisches Institut, Universität Münster, Münster, Germany; Research Group of Organic Chemistry, Department of Chemistry and Department of Bioengineering Sciences, Vrije Universiteit Brussel (VUB), Brussels, Belgium

**Keywords:** Haloarchaea, metabolic profiling, structure elucidation, aromatic metabolism, PAA pathway, gene expression

## Abstract

Despite major advances in our understanding of haloarchaeal biology, secondary metabolism and the production of extracellular metabolites remain poorly understood. Characterizing these molecules is essential for uncovering the metabolic strategies, environmental adaptations, and cell–cell communication mechanisms of haloarchaea. In this study, we provide a bottom-up investigation of exometabolites in the model organism *Haloferax volcanii*. Different growth media were screened for their metabolic diversity and a whey simulation medium, mimicking the composition of dairy whey, was selected for in-depth analysis. Seven aromatic metabolites were identified: phenylacetic acid, 4-hydroxyphenylacetic acid, 4-hydroxybenzoic acid, phenyllactic acid, *N*-acetyl-phenylalanine, *N*-acetyl-tryptophan and 3-hydroxyacetyl indole. Effects on growth and cellular morphology were monitored for all the identified compounds. Based on evidence for their regulatory roles in other organisms, four compounds were selected for investigation of their effects on the *H. volcanii* transcriptome. The addition of phenylacetic acid (PAA) upregulated three putative PAA pathway genes: *paaA, paaB* and *paaC*. Bioinformatic analysis subsequently identified a gene cluster spanning from HVO_A0505 to HVO_A0525 that encodes an almost complete PAA catabolic pathway. RT-qPCR analysis of several of these putative PAA pathway genes in both PAA synthesis and degradation conditions confirmed that the pathway is actively transcribed and tightly regulated in response to the tested conditions. These findings provide the first experimental evidence of an active aerobic hybrid PAA pathway in (halo)archaea and expand our understanding of archaeal aromatic compound catabolism.

**Importance:** Although several haloarchaeal extracellular products, including halocins, exoenzymes, and siderophores, have been characterized, the broader diversity and functions of extracellular small molecules remain largely unexplored. Identifying their biosynthetic genes or gene clusters through bioinformatic approaches alone is challenging because archaeal proteins often show limited homology to their bacterial counterparts and archaeal metabolism contains many unique features. Here, we present a bottom-up investigation of extracellular small molecules produced by the haloarchaeon *Haloferax volcanii*, integrating metabolite identification with phenotypic analyses and transcriptomic profiling. Using phenylacetic acid as a case study, we uncovered and demonstrated the activity of a previously uncharacterized aromatic catabolic pathway in haloarchaea. These findings highlight the value of studying extracellular small molecules to advance our understanding of archaeal secondary metabolism and cell–cell communication.

## Introduction

Haloarchaea thrive in extremely saline environments and withstand different, often co-occurring, stress factors such as osmotic stress, UV irradiation and desiccation. *Haloferax volcanii* has evolved into a true model species for haloarchaea owing to its easy cultivation and the availability of genetic tools, which helped to lay the foundations of (halo)archaeal biology (Pohlschroder et al., 2025). Studying extracellular compounds can expand this fundamental knowledge by revealing the diverse cellular processes that shape haloarchaeal physiology and interactions with the environment.

Haloarchaea are known to secrete antimicrobial proteins and peptides termed halocins, in reference of their bacterial counterparts bacteriocins (Meseguer & Rodriguez-Valera, 1985; Rodriguez-Valera et al., 1982). These antimicrobials give the producer an ecological advantage, allowing competition in environments where resources are scarce. Halocin production is considered to be a near universal trait among rod-shaped haloarchaea (Torreblanca et al., 1994), and different halocins have been characterized, most notably halocins H4, C8 and S8 (Kumar et al., 2021). Next to its antimicrobial role, halocin H4 also promotes DNA uptake in *Haloferax mediterranei* (Chen et al., 2019). Besides these antimicrobials, a number of secreted enzymes have been characterized including proteases, amylases and lipases among others (Amoozegar et al., 2017). Both halocins and halophilic exoenzymes have considerable biotechnological potential. Halocins may be applied in salted-food processing and leather curing (Birbir et al., 2004). Halophilic exoenzymes are inherently stable under high-salinity conditions and are often polyextremophilic, remaining active across broad ranges of temperature and pH. Some also function at low water activity and can hence be used in high concentrations of organic solvents, making them attractive for multiple industries (Eichler, 2001; Litchfield, 2011).

In contrast to these extracellular proteins and peptides, the identity and biological functions of small organic molecules released by haloarchaea remain largely unexplored. Nevertheless, the few characterized examples illustrate their potential importance in haloarchaeal physiology and environmental adaptation. Among these are siderophores, which chelate iron and can enhance fitness under iron-limiting conditions. In *Haloferax volcanii*, the *iuc* gene cluster encodes for siderophore biosynthesis genes (Niessen & Soppa, 2020). After intracellular synthesis, the siderophore is exported to the extracellular space to scavenge Fe^3+^ and subsequently imported again, which happens through a recently discovered RND family permease (Niessen & Soppa, 2020; Sailer et al., 2024). Some haloarchaea also produce diketopiperazines (DKP). These small cyclic peptides are known to act as signaling molecules in bacteria, where they interfere with traditional acyl-homoserine-lactone (AHL) based signaling (Holden et al., 1999). Both *Natrinema hispanicum* and *Haloferax volcanii* produce several DKPs, but their biological function and biosynthesis remain unknown to date (Charlesworth & Burns, 2015; Chatterjee et al., 2025; Tommonaro et al., 2011). Recently, *H. volcanii* was reported to produce a molecule that regulates cell-density-dependent changes in cell morphology, but the molecular structure of this molecule currently remains unknown (Chatterjee et al., 2025). Next to these biologically active small molecules, a range of organic acids, such as acetic acid, pyruvic acid and lactic acid, have been characterized as metabolic overflows in *Haloarchaea* (Oren, 2017).

Although these studies provide initial insights into extracellular compounds in haloarchaea, identifying novel extracellular secondary metabolites could reveal fundamental aspects of haloarchaeal metabolism, environmental adaptation and cell–cell communication. In this study, we used a bottom-up screening approach to investigate extracellular organic secondary metabolites in *H. volcanii*, combining metabolic profiling, structure elucidation, phenotypic analyses and gene expression assays to explore their potential biological roles.

## Material and Methods

### Strains, media and cultivation conditions

*Haloferax volcanii* H26 was cultivated at 42°C and 125 rpm in an orbital shaker in different liquid media. The whey simulation medium is a rich medium containing yeast extract and an equimolar mix of glucose and galactose to mimic the composition of dairy whey, and was prepared as described elsewhere (“medium C” in Pais et al., 2016). The rich YPC medium and the minimal medium Hv-min (Dyall-Smith et al., 2009) as well as the semi-defined medium Hv-CAB (de Silva et al., 2021) were prepared as described elsewhere. The defined PAA-min medium was derived from the Hv-min minimal medium, where the carbon source was replaced by 5 mM phenylacetic acid. The Hv-min, Hv-CAB and PAA-min media were supplemented with 50 µg/mL uracil.

Growth was monitored by measuring optical density at 600 nm (OD_600_). When mentioned, growth media were supplemented with 100 µM of compounds starting from following stocks: phenylacetic acid (Sigma-Aldrich; dissolved at 10 mM in H_2_O), 4-hydroxyphenylacetic acid (Sigma-Aldrich; dissolved at 10 mM in H_2_O), 4-hydroxybenzoic acid (Sigma-Aldrich; dissolved at 10 mM in H_2_O), 3-hydroxyacetyl indole (ChemBridge Corporation; dissolved at 10 mM in DMSO), *N*-acetyl-*L*-tryptophan (BLDpharm; dissolved at 10 mM in DMSO), *N*-acetyl-*D/L*-phenylalanine (in-house synthesis, Supplementary Methods; dissolved at 10 mM in DMSO) and *L*-phenyllactic acid (Fluorochem; dissolved at 10 mM in H_2_O). Growth curves were modeled in R (Supplementary Methods).

### Ethyl acetate extraction of culture supernatant

*Haloferax volcanii* cultures (200 mL) were grown until late stationary phase, centrifuged (5000 g, 25 min, 18 °C) and filtered (0.2 µm bottle-top filter, Nalgene). Liquid-liquid extraction was performed using ethyl acetate (1:1 v/v, twice). The crude ethyl acetate extract was dried over anhydrous MgSO_4_, filtered over a borosilicate glass filter, concentrated by rotary evaporation and samples were taken for crude analysis. Volatiles were then removed by overnight lyophilization (VirTis Benchtop Pro lyophilizer with Omnitronics^TM^ controller) and the extract was redissolved in an appropriate solvent based on the downstream applications. The same process was performed on “blank” samples, consisting of growth medium and necessary additives, without cells.

### Chromatographic isolation and purification of the main *H. volcanii* whey supernatant constituents

A total culture volume of 2 L of *H. volcanii* was grown in whey simulation medium until late stationary phase (OD_600_ 1.08) and extracted using ethyl acetate as described above. The lyophilized extract was redissolved in 15 mL 20% v/v dimethylsulfoxide in H_2_O and 0.5 mL portions of the extract were purified on a semi-preparative HPLC system. The HPLC system (Agilent Technologies 1100 series) contained a G1322A Degasser, a G1311A Quaternary Pump, a Rheodyne injector with a 1 mL sample loop, a G1316A column compartment and a G1314B variable wavelength detector (1200 Series). The stationary phase consisted of a VP NUCLEODUR C18 HTec column (250 x 10 mm, 5 µm, 110 Å; Macherey Nagel) and the mobile phase of an ACN/H_2_O + 0.1% TFA gradient going from 5 to 50% ACN in 45 minutes with a flow rate of 2.8 mL/min. Peaks were collected manually and fractions from subsequent semi-prep runs were combined after confirming their composition on the analytical HPLC setup, as described below. Combined fractions were dried by lyophilization and redissolved in an appropriate solvent based on the downstream applications.

### Chromatographic analysis – Analytical HPLC

Crude samples, semi-prep fractions and synthetic reference compounds were subjected to chromatographical analysis on an analytical HPLC system. The HPLC system was the same as described above, but was equipped with a G1313A ALS Auto Sampler instead of the Rheodyne injector. The stationary phase consisted of an analytical EC NUCLEODUR C18 HTec column (250 x 4 mm, 5 µm, 110 Å; Macherey Nagel) and the mobile phase consisted of an ACN/H_2_O + 0.1% TFA gradient going from 5 to 50% ACN in 30 minutes with a flow rate of 1 mL/min.

### Mass spectrometry – GC-EI-MS

Crude samples were silylated with 50 µL of MSTFA at 80 °C for 10 minutes prior to analysis by gas chromatography–mass spectrometry (GC-MS) with electron ionization (EI). Accurate-mass spectra were acquired using a Trace 1310 GC coupled to a Q Exactive Orbitrap mass spectrometer (Thermo Fisher Scientific). Separation was performed using a Thermo Gold TG-5SILMS capillary column (30 m × 0.25 mm i.d., 0.25 µm film thickness), which provides separation characteristics comparable to those of an HP-5 column. For more reliable database searches, the same samples were additionally analyzed using a Trace 1310 GC coupled to an ISQ 7000 Single Quadrupole Mass Spectrometer (Thermo Fisher Scientific). Separation was performed using a Thermo Gold TG-5HT capillary column (30 m × 0.25 mm i.d., 0.1 µm film thickness), which provides separation characteristics comparable to those of an HP-5 column. Database searches were performed against the most recent NIST26 database. Library hits with both similarity index (SI) and reverse similarity index (RSI) values above 800 were considered relevant.

### Mass spectrometry – LC-ESI-MS

Combined semi-prep fractions and synthetic references were subjected to ultra-performance liquid chromatography-mass spectrometry (UPLC-MS) on a Synapt XS mass detector (Waters Corporation) consisting of an Acquity Premier System UPLC unit and a Lockspray Exact Mass Ionization MS unit. Leucine enkephalin was used as a reference. The UPLC unit consisted of a Binary Solvent Manager, Sample Manager FTN, Column Manager and PDA eλ Detector and was equipped with an AcquityTM Premier, Peptide CSH C18 130 Å, 1.7µm, 2.1 x 100 mm column as stationary phase. The mobile phase consisted of 0.1% formic acid in water (A) and 0.1% formic acid in acetonitrile (B) with a gradient going from 1% to 99% of B over 10 minutes with a flow rate of 0.4 mL/min after which the gradient remained at 99% B until 12 min.

### Nuclear Magnetic Resonance spectroscopic analysis

Crude samples, combined semi-prep fractions and synthetic references were subjected to nuclear magnetic resonance (NMR) spectroscopic analysis on either a 400 MHz Avance Neo spectrometer (Bruker) or an 800 MHz Avance III HD spectrophotometer (Bruker) equipped with a TCI cryoprobe (see Supplementary Information for details).

### Chromobacterium violaceum *CV026 biosensor assay*

Lyophilized crude and blank extracts were reconstructed in ethyl acetate and spotted onto glass-backed C18-modified RP thin-layer chromatography (TLC) plates alongside positive controls of *N*-butanoyl-*L*-homoserine lactone (C4-HSL 100 µM in methanol) and *N*-hexanoyl-*DL*-homoserine lactone (C6-HSL 10 µM in methanol). The TLC was run in a 60:40 methanol:H_2_O mixture and plates were left to dry completely. A *C. violaceum* CV026 overnight culture (30°C, 180 rpm orbital shaker, LB + 20 µg/mL kanamycin) was added in a 1/10 ratio to cooled LB soft agar (0.6% agar, 42°C) and supplemented with 20 µg/mL kanamycin. Dried TLC plates were covered with the soft agar-biosensor mixture in petri dishes and incubated overnight at 30°C. This method was repeated for the analysis of the active fractions D, E and G (dissolved in dichloromethane).

Dried combined HPLC fractions and synthetic controls (reconstructed at 10 mM in methanol) were used in a spot assay, alongside a positive control of C6-HSL. Samples were spotted onto a TLC-plate piece and after drying, covered with the *C. violaceum*-LB agar mix described previously. Spots were visualized after overnight incubation at 30°C. The quorum sensing (QS) biosensor *Chromobacterium violaceum* CV026 was obtained courtesy of Prof. Dr. Susanne Fetzner (University of Münster, Germany).

### Microscopy

*Haloferax volcanii* cultures were inoculated to a starting OD_600_ of 0.0002 (e.g. 20 µL of OD_600_ 0.05) in 5 mL whey simulation medium in round-bottom culture tubes and grown at 42°C on a Fisherbrand^TM^ tube rotator (speed 20). Synthetic compounds were added at a concentration of 100 µM, as described previously. For fractions D, E and G, 50 µL volumes were taken from the samples used in the biosensor assays, dichloromethane was evaporated by nitrogen blowdown, the fractions were redissolved in 50 µL dimethylsulfoxide and added to 5 mL cultures. When the cultures reached early exponential phase (OD_600_ = 0.05-0.10), 1 mL samples were centrifuged (4900 g, 6 min), resuspended in 5 µL supernatant and visualized using a Nikon Eclipse Ti2 microscope.

### Quantification of phenylacetic acid levels using HPLC

Phenylacetic acid (PAA) levels were quantified using the previously described analytical HPLC system. A calibration curve was constructed using references of 500, 250, 100, 50, 25 and 10 µM PAA in MilliQ water. The measured area under the peak was plotted as a function of the initial concentration, yielding equation (1). PAA levels were quantified in growing cultures by taking 500 µL samples at 24-hour intervals, centrifuging (5000 g, 8 min), filter sterilizing (0.2 µm syringe filter) and making a 1:1 dilution in 1:1 ACN:H_2_O +0.1% TFA. The PAA concentration [PAA] was then calculated using Equation 1 and taking into account the dilution factor.

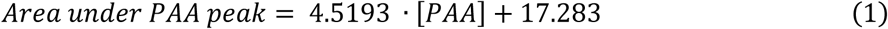

### RNA extraction, cDNA preparation and gene expression analysis

RNA was extracted using the RNeasy Mini Kit (Qiagen) with two consecutive DNase treatments according to manufacturer’s instructions for use in either RNA-seq or RT-qPCR experiments.

For the RNA-seq experiments, RNA was extracted from quadruplicate 20 mL cultures. Liquid cultures were inoculated at an OD_600_ of 0.025 and grown until an OD_600_ of 0.050 in whey medium with the addition of 100 µM PAA, 4OH-PAA or 4OH-BA (stock solution: 10 mM in H_2_O), 100 µM 3HAI (stock solution: 10 mM in DMSO), 200 µL H_2_O or 200 µL DMSO. RNA samples were stored at -80°C until sequencing.

For the RT-qPCR experiments, RNA was extracted from triplicate 20 mL cultures. For the whey medium, exponential phase samples were extracted at 24 hours of growth using 10 mL culture volumes and stationary phase samples at 54 hours of growth using 5 mL. For the Hv-min and PAA-min media, exponential phase samples were extracted from 2 mL culture volumes at 24 and 72 hours of growth respectively. For each sample, 1 µg of RNA was converted to cDNA using the GoScriptTM Reverse Transcriptase (RT) kit (Promega) following manufacturer’s instructions. A no-RT control was included for each condition, where RT was replaced by water. cDNA samples were stored at -20 °C until RT-qPCR analysis. Gene expression was analyzed by either RT-qPCR or RNA-seq (Supplementary Methods).

### Bioinformatic search for PAA gene homologs in *H. volcanii*

Known PAA genes from *Escherichia coli* K12 MG1655 were used as queries for protein-protein BLASTs (BLASTp 2.17.0+, NCBI) using the refseq_protein database, BLOSUM45 scoring matrix and *Haloferax volcanii* DS2 (taxid:309800) as the target. Each BLASTp *H. volcanii* DS2 hit was then compared to its respective *E. coli* K12 query in a pairwise sequence alignment (PSA) using EMBOSS Water on the EMBL-EBI Job Dispatcher with a BLOSUM45 scoring matrix. HVO_A0511 was manually included in the PaaE comparison based on its automated NCBI Gene annotation. PAA gene homologs were identified based on both PSA percentage similarity and genomic location. The analysis focused on genes located within 20 genes upstream or downstream of the original RNA-seq hits (HVO_A0507–HVO_A0509).

## Results

### Characterization of *H. volcanii* on standard growth media and whey simulation medium

*Haloferax volcanii* was phenotypically and metabolically assessed in standard literature *Haloferax* growth media (YPC, Hv-min, Hv-CAB) as well as a “whey simulation” medium, mimicking the composition of dairy whey with an equimolar mix of glucose and galactose. Modeling of the measured growth (OD_600_) estimated the maximal specific growth rates at 0.248 ± 0.007, 0.189 ± 0.001, 0.179 ± 0.004 and 0.259 ± 0.011 h^-1^ for YPC, Hv-min, Hv-CAB and whey simulation respectively. The maximum optical density was about double in the YPC and HV-min media (2.463 ± 0.042 and 2.251 ± 0.028) than in Hv-CAB and whey simulation media (1.166 ± 0.003 and 1.157 ± 0.012) (Figure 1A; Supplementary Table S2).

**Figure 1:**
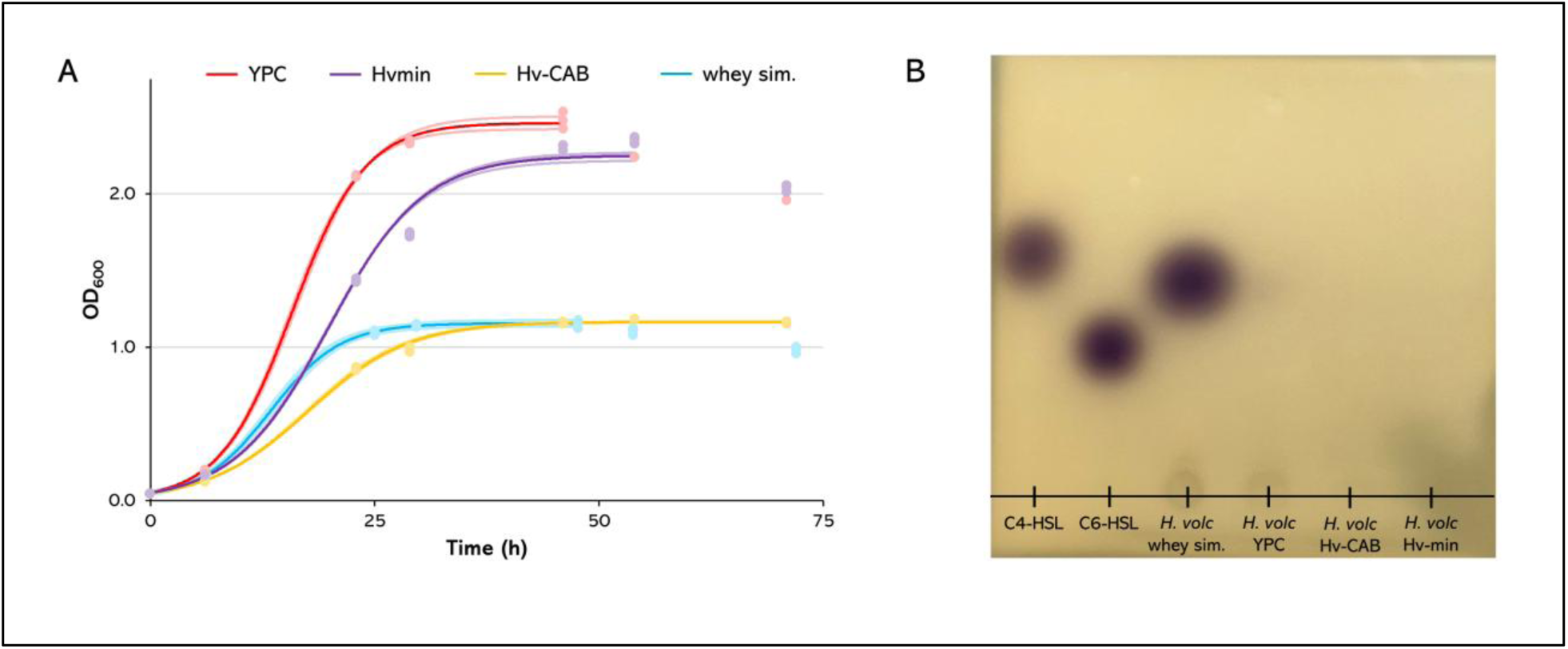
**A.** Growth of *H. volcanii* on standard literature growth media (YPC, Hv-min, Hv-CAB) and whey simulation medium, as the optical density at 600 nm (OD_600_) over time. Measurements of three biological replicates are indicated by dots in their respective muted colors. Modeled growth curves of each separate biological replicate are indicated in the muted solid lines. Average values of the three modeled biological replicates are plotted in the solid vivid lines. **B**. TLC of crude extracts of *H. volcanii* grown on different media alongside positive controls C4-HSL and C6-HSL, visualized by *C. violaceum* CV026 biosensor overlay.

In addition to growth characteristics, the extracellular metabolite profiles of the four culture conditions were investigated. Cultures were grown to stationary phase, extracted with ethyl acetate and characterized using chromatographic, spectroscopic and bioanalytical methods. HPLC analysis revealed a metabolic diversity dependent of the growth medium (Figure 2A). The most prominent features were a peak at 24.5 min, which was strongest in the whey simulation medium but also detected at lower intensities in YPC and Hv-CAB, and a peak at 33.8 min in YPC. Both peaks showed high absorbance at 214 nm. At lower absorbance intensities, numerous additional peaks were observed across all tested media, revealing an uncharacterized metabolic diversity with potential for further exploration. NMR analysis of the crudes revealed some characteristic downfield signals (Figure 2B, Supplementary Figure S2). Aromatic protons (7.3 ppm) were detected in the Hv-CAB, YPC and whey simulation media, although the signal is much more abundant in the latter. In the whey extract, a broad peak is also detected at 12.0 ppm, which is characteristic of a carboxylic acid signal. Finally, the crude extracts were screened using a bacterial quorum sensing (QS) biosensor to detect potential archaeal cell–cell communication molecules. Only the whey medium extract activated the *C. violaceum* CV026 biosensor (Figure 1B, Supplementary Figure S3A).

**Figure 2:**
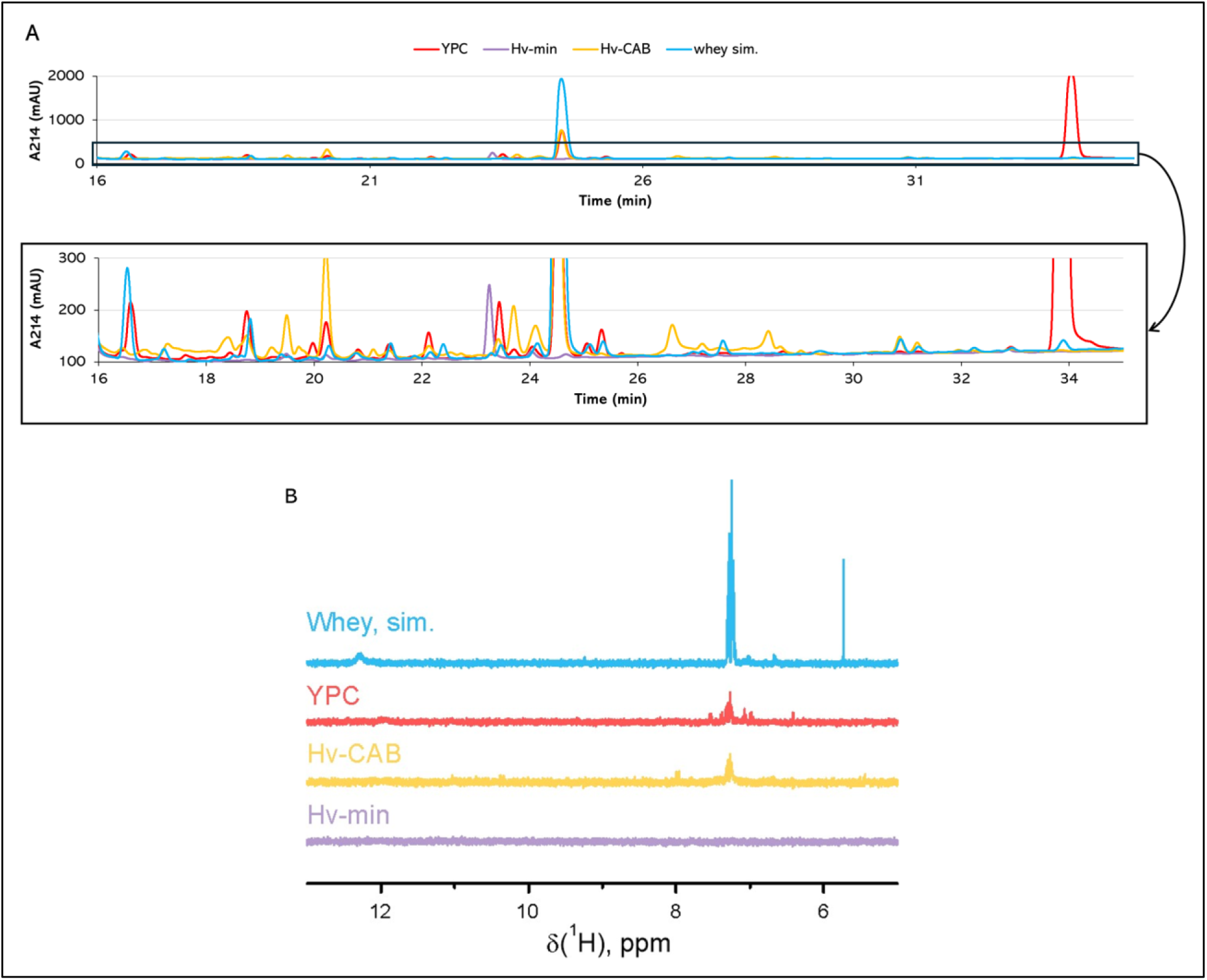
**A.** Analytical HPLC profiles of crude extracts of *H. volcanii* grown on different media. **B.** ^1^H-NMR spectra of crude extracts of *H. volcanii* grown on different media.

Combining the phenotypic and metabolic characterization, the whey extract was selected for an in-depth structure elucidation analysis, as prominent aromatic signals were detected and biosensor activity hints to the potential presence of bioactive compounds.

### Structure elucidation reveals a diversity of aromatic compounds in the *H. volcanii* whey extract

A concentrated *H. volcanii* whey medium extract was prepared from a tenfold larger culture volume and subjected to in-depth structural elucidation using complementary chromatographic (LC and GC) and spectroscopic (MS and NMR) techniques. The concentrated crude extract was then lyophilized to remove volatiles, and repeatedly fractionated by semi-preparative HPLC. The purity of the fractions was checked by analytical HPLC, corresponding fractions of subsequent semi-prep runs were combined, and their structures were elucidated using NMR techniques (^1^H-NMR, HSQC, HMBC, COSY, ^13^C-DEPTQ, ^13^C-APT) and UPLC-MS. This methodology allowed for the identification of 4-hydroxybenzoic acid (4OHBA), 4-hydroxyphenylacetic acid (4OHPAA), *N*-acetyl-phenylalanine (*N*-Ac-Phe), phenyllactic acid (PhLA), 3-hydroxyacetyl indole (3HAI), *N*-acetyl-tryptophan (*N*-Ac-Trp) and phenylacetic acid (PAA) (Figure 3, Supplementary Figure S1, Supplementary Information). Compound “G” could not be fully structurally elucidated due to low purity. However, NMR data indicate the presence of a disubstituted styrene, or indole, core.

**Figure 3:**
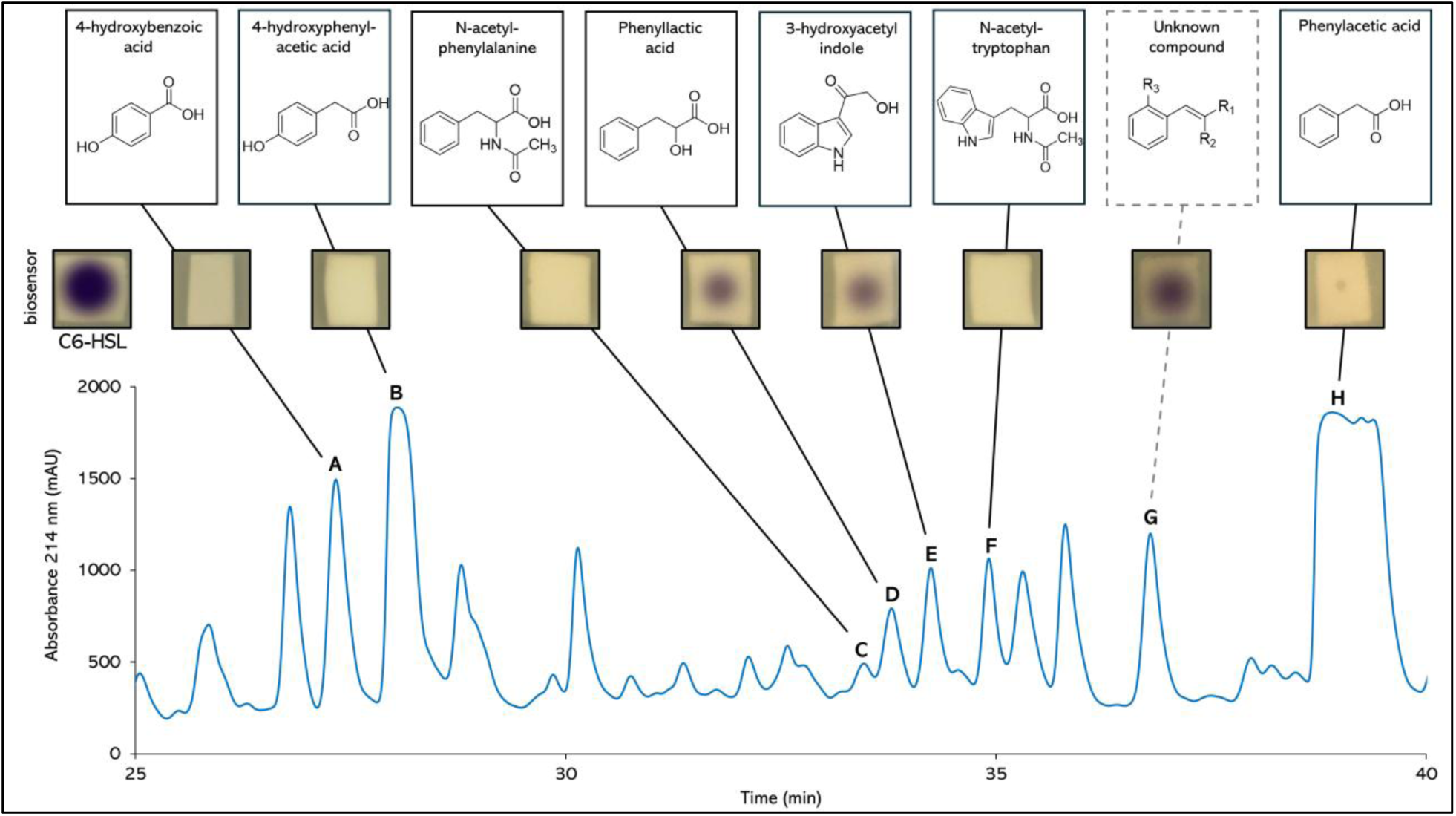
Structure elucidation of the main compounds in *H. volcanii* whey extract. Semi-preparative HPLC chromatogram with indications of the investigated fractions (A-H), accompanied by *Chromobacterium violaceum* CV026 biosensor spot assays and annotation of the elucidated structures. C6-HSL was used as a positive control in the biosensor spot assay.

To complement the separation and structure-elucidation workflow, the silylated crude extract was analyzed by GC-MS and the resulting mass spectra were compared with reference spectra in the NIST database. This approach detected 2-methylbutyric acid, 3-methylbutyric acid and PAA as the main constituents of the crude (18.50, 26.64 and 32.87% relative abundances respectively), alongside lower amounts of 2-methylpropanoic acid, methylamine, tiglic acid and 4OHPAA (Supplementary Table S3). The presence of 2/3-methylbutyric acid and PAA was also detected in the crude NMR (Supplementary Information).

As the crude extract activated the *C. violaceum* CV026 biosensor (Figure 1B), the purified fractions were tested against the biosensor in a spot assay. Only fractions D, E and G, containing PhLA, 3HAI and the substituted styrene respectively, elicited a biosensor response (Figure 3). However, the synthetic PhLA and 3HAI references did not activate the biosensor, indicating that it is likely a co-purified compound that is active in fractions D and E rather than the main constituent of these fractions (Supplementary Figure S4). The analytical data provided no structural information or candidate molecular masses for this impurity, suggesting that it is present at low abundance and that the biosensor is highly sensitive to the unidentified compound. For fraction G, it is currently impossible to say whether it is the substituted styrene or another co-purified impurity that is responsible for the biosensor activation. Fractions D, E and G were analyzed together with the crude extract in a TLC based biosensor assay (Supplementary Figure S3B). However, the assay could not determine whether these fractions contained the same active compound or structurally related analogs. The similar retention times of fractions D and E during semi-preparative HPLC suggest that they may contain the same bioactive molecule. In contrast, fraction G eluted several minutes later, indicating that its biosensor activity likely originates from a chemically distinct compound.

### The impacts of the identified compounds on *H. volcanii* phenotype and gene transcription

The phenotypical impact of each of the identified compounds was assessed by looking at growth characteristics and early exponential cell shape with the addition of 100 µM pure synthetic compound. None of the compounds had notable effects on either growth or cell morphology (Supplementary Figures S5, S7 & S8). As fractions D, E and G showed biosensor activation, the impact of these fractions on cell shape were investigated directly, however none of the fractions caused cell shape changes at the investigated concentrations (Supplementary Figure S6).

For four of the identified compounds (4OH-BA, 4OH-PAA, 3HAI and PAA), effects on transcriptional gene expression were investigated in an RNA-seq setup (Supplementary Tables S4-S8). The addition of 4OHBA resulted in the upregulation of only one gene, HVO_0612, encoding for an UspA domain protein. 4OHPAA addition downregulated 9 genes, 5 of which were annotated as “uncharacterized proteins”. 3HAI addition upregulated HVO_2579, HVO_2580 and HVO_2581 predicted to encode for nicotinate-nucleotide pyrophosphorylase (NadC), L-aspartate oxidase (NadB) and quinolinate synthase A (NadA) which are proposed to be involved in cofactor NAD+ biosynthesis. Six genes were also downregulated by addition of 3HAI, 3 of which were again annotated as “uncharacterized proteins”. Lastly, addition of PAA upregulated HVO_A0507, HVO_A0508 and HVO_A0509 which are predicted to encode for 1,2-phenylacetyl-CoA epoxidase subunits A, B and C respectively. Bacterial homologs of these genes are a part of a phenyl acetate degradation pathway, which is a well described aromatic degradation pathway in bacteria.

### Phenylacetic acid is part of a novel aromatic catabolism in *H. volcanii*

Phenylacetic acid was identified as the most prominent metabolite in the *H. volcanii* whey extract (Figure 3) and feeding of PAA resulted in the upregulation of 3 genes, HVO_A0507 – 08 – 09, potentially involved in a PAA degradation pathway as seen in many bacteria (Figure 4A). To get a better picture of this putative PAA pathway in *H. volcanii*, a bioinformatic approach was employed. Known *E. coli* K12 MG1655 PAA genes were used as a query for a protein-protein BLAST against *H. volcanii* DS2 (Supplementary Table S9). For each hit, a PSA was performed to its *E. coli* query sequence (Supplementary Table S10). Both the PSA outcome and the genomic proximity to the previously identified HVO_A0507-08-09 genes, were taken into account for the annotation of potential PAA pathway genes in *H. volcanii*. A gene cluster spanning from HVO_A0505 to HVO_A0525 was identified (Figures 4B, 4C and Supplementary Table S11). No homologs of PaaX and PaaY were found in *H. volcanii*.

**Figure 4:**
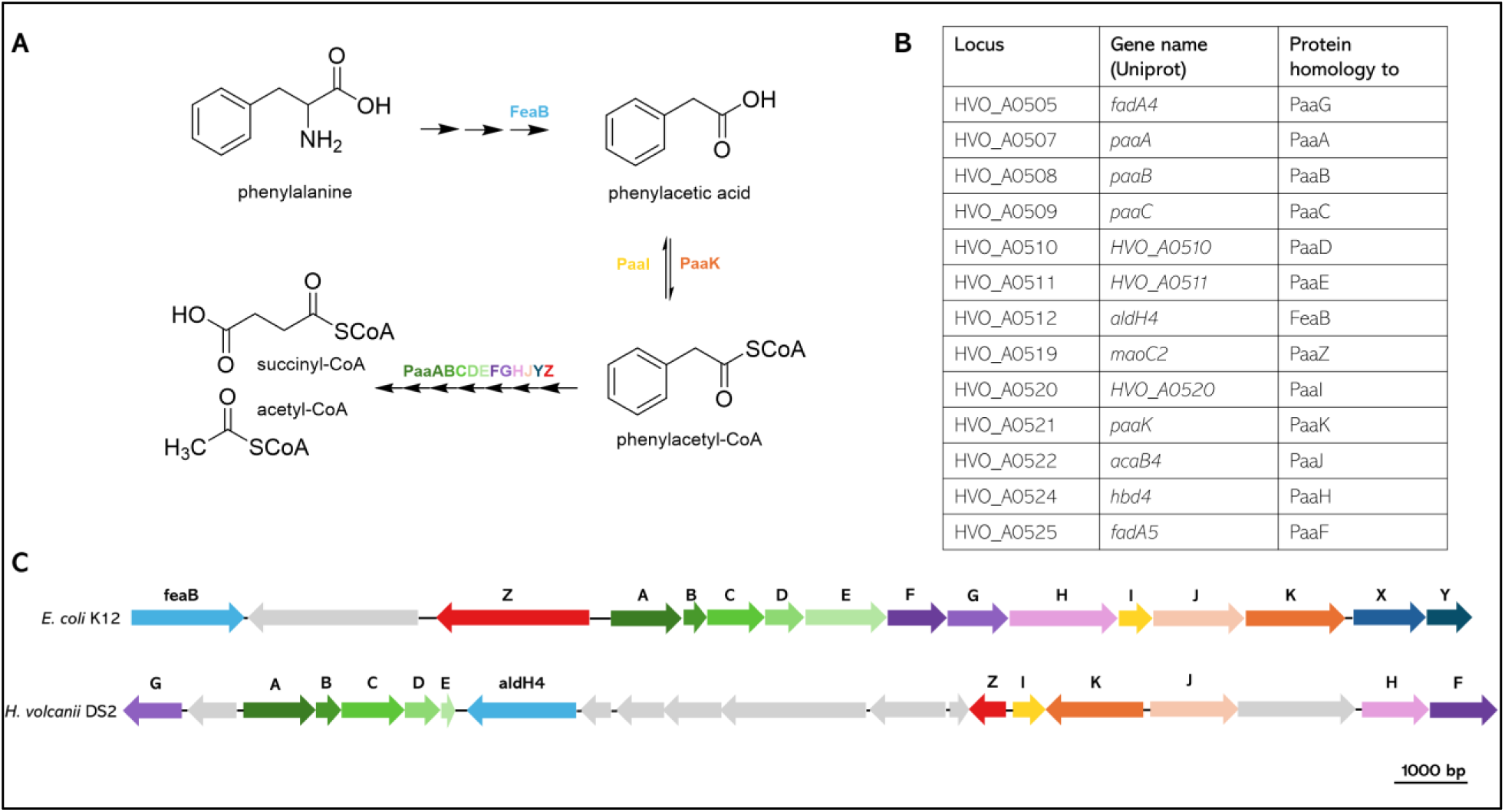
Insights into the putative PAA pathway of *H. volcanii*. **A**. PAA pathway in *E. coli* K12, with indication of the involved enzymes: FeaB = phenylacetaldehyde dehydrogenase; PaaK = phenylacetate-CoA ligase; PaaI = acyl-CoA thioesterase; PaaABCDE = 1,2-phenylacetyl-CoA epoxidase, subunits A,B,C,D,E; PaaF = 2,3-dehydroadipyl-CoA hydratase; PaaG = 1,2-epoxyphenylacetyl-CoA isomerase; PaaH = 3-hydroxyadipyl-CoA dehydrogenase; PaaJ = 3-oxoadipyl-CoA/3-oxo-5,6-dehydrosuberyl-CoA thiolase; PaaY = 2-hydroxycyclohepta-1,4,6-triene-1-carboxyl-CoA thioesterase; PaaZ = oxepin-CoA hydrolase/3-oxo-5,6-dehydrosuberyl-CoA semialdehyde dehydrogenase. **B**. Putative PAA gene cluster in *H. volcanii*, based on homology to the *E. coli* K12 PAA enzymes. **C**. Visual representation of the genomic neighborhood of the PAA gene cluster in *E. coli* K12 and the putative PAA gene cluster in *H. volcanii*, color coded as in A.

To confirm the activity of the putative PAA-pathway in *H. volcanii*, the PAA catabolic activity of the strain was tested by employing a Hv-min based minimal growth medium with PAA as the sole carbon source (“PAA-min”). Both the PAA levels and the OD_600_ were monitored over time (Figure 5B), proving the strain’s PAA catabolic activity by a coupled OD_600_ increase and PAA level decrease. PAA synthesis in the whey medium was also quantified over time, showing increasing production during growth with a maximal measured concentration of 235 ± 22 µM at 72 h (Figure 5A).

**Figure 5:**
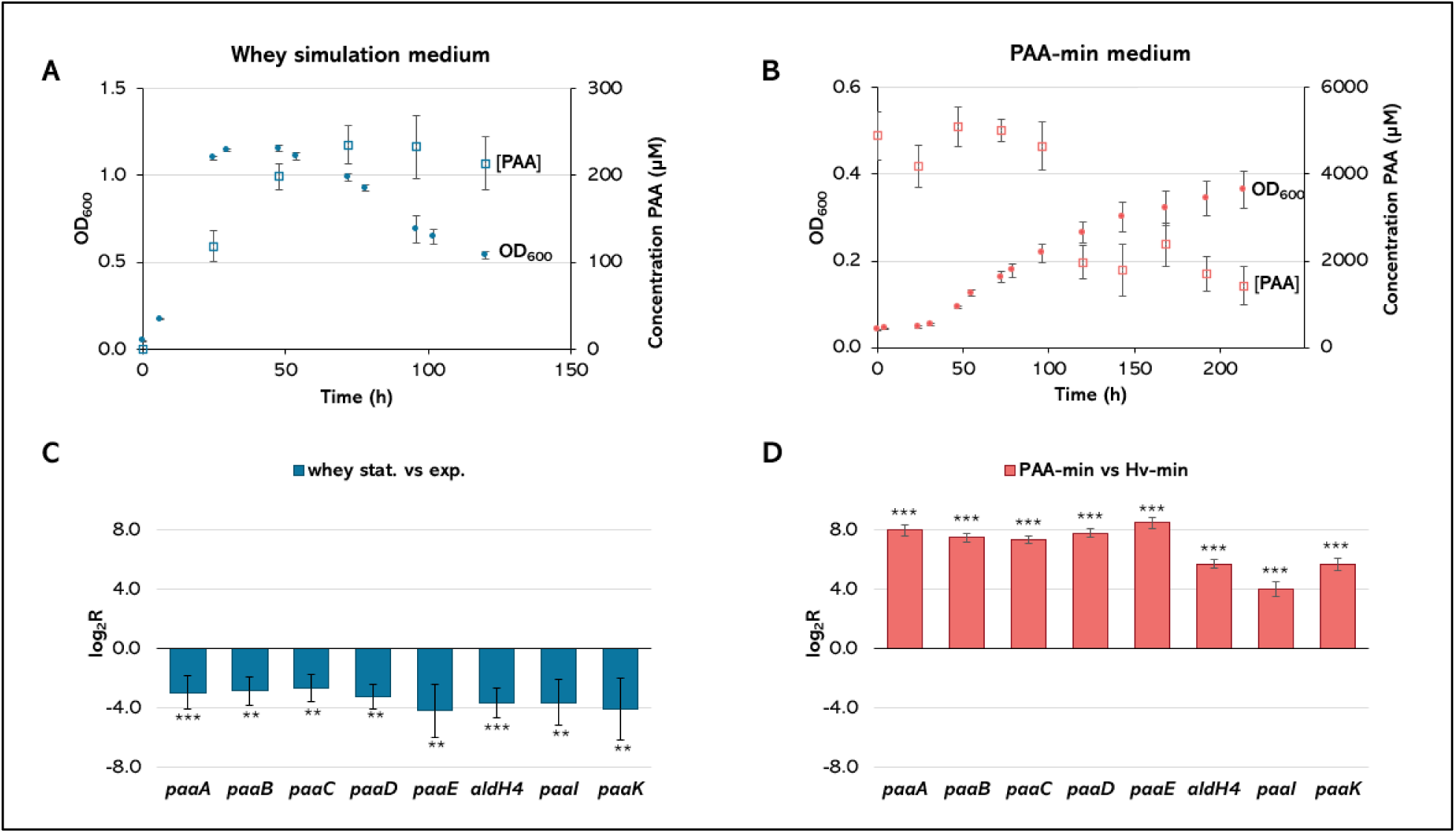
PAA synthesis and degradation in *H. volcanii*. **A**. Growth (OD_600_) and PAA production by *H. volcanii* in whey simulation medium. Data points represent the average of 3 biological replicates with error bars marking the standard deviation. **B**. Growth (OD_600_) and PAA depletion by *H. volcanii* in PAA-min medium. Data points represent the average of 3 biological replicates with error bars marking the standard deviation. **C-D**. Relative gene expression ratios (log_2_R) of putative PAA genes around the PAA central point in PAA synthesis (**C**) and degradation (**D**) conditions, as determined by RT-qPCR. Values represent the average of 3 biological replicates with error bars marking the standard deviation. Ct values were compared using a statistical t-test. ** indicates P = .01–.001, *** indicates P < .001.

To verify the involvement of the predicted *H.* volcanii PAA genes, transcriptional levels of the genes involved in the pathway steps next to the PAA link were monitored by RT-qPCR in both PAA synthesis and degradation conditions. For the synthesis condition, a comparison was made between stationary phase and exponential phase in the whey medium and all monitored genes were downregulated (Figure 5C). For the degradation condition, PAA-min medium was compared to Hv-min and all monitored genes were found to be highly upregulated (Figure 5D).

## Discussion

By combining different analytical techniques, we structurally identified several aromatic compounds in the supernatant of *H. volcanii* cultures. Analysis across different growth media revealed that metabolite production varied substantially with environmental conditions.

Transcriptomic data suggested that *H. volcanii* could both produce and catabolize PAA. PAA addition upregulated the *paaA*, *paaB*, and *paaC* genes, which could be part of an aerobic hybrid PAA pathway. Complementary bioinformatic screening identified a gene cluster spanning from HVO_A0505 to HVO_A0525 that encodes an almost complete aerobic hybrid PAA pathway, lacking only homologs of PaaX and PaaY. This finding is consistent with a previous bioinformatic study that reported the presence of a partial PAA pathway in the *H. volcanii* genome, without specifying the genomic loci involved (Arreola-Calderon et al., 2026; Table S7). For PaaE, we identified a highly truncated homolog, which explains why PaaE was classified as absent in the previous study. We experimentally confirmed the activity of the PAA pathway by demonstrating that *H. volcanii* can grow on PAA as the sole carbon source and that several putative PAA-pathway genes are tightly regulated under both PAA synthesis and degradation conditions.

In general, PAA can be catabolized through three distinct strategies: (1) an aerobic pathway in which dioxygenases cleave the aromatic ring; (2) an anaerobic pathway in which PAA is converted to the central metabolite benzoyl-CoA before hydrolytic ring cleavage; and (3) an aerobic hybrid pathway in which PAA is first activated by conjugation to CoA, followed by ring hydrolysis via an epoxide intermediate (Teufel et al., 2010). Several haloarchaea have been shown to use the aerobic pathway for aromatic compound catabolism and associated dioxygenases have been identified (Erdoǧmuş et al., 2013; Fairley et al., 2006; Fu & Oriel, 1998). In contrast, archaeal use of the anaerobic benzoyl-CoA pathway has been reported only in the hyperthermophile *Ferroglobus placidus* (Schmid et al., 2015). The occurrence of the aerobic hybrid PAA pathway in archaea has been investigated through bioinformatic analyses, with the presence of phenylacetyl-CoA ligase (PaaK) used as a key indicator of the pathway (Arreola-Calderon et al., 2026; Liu et al., 2020). Although PaaK was initially reported in 14.9% of archaeal genomes (Liu et al., 2020), a subsequent analysis showed that most archaea encode incomplete PAA pathways and identified a PaaK-associated pathway in only 32 halobacterial genomes (Arreola-Calderon et al., 2026). By combining a bioinformatic screening in *H. volcanii* with targeted monitoring of putative PAA gene expression, our study provides the first experimental evidence that the aerobic hybrid PAA pathway is functional in (halo)archaea.

Alongside PAA, the transcriptomic effects of 4OHBA, 4OHPAA, and 3HAI addition were investigated. These four compounds were selected based on evidence of their regulatory roles in other organisms. In *Lysobacter enzymogenes*, 4OHBA regulates antibiotic production (Su et al., 2017). It has also been identified as a QS molecule in *Shigella sonnei*, where it regulates pathogenicity, biofilm formation, and exopolysaccharide production (M. Wang et al., 2023). The plant-pathogenic fungus *Neofusicoccum parvum* produces 4OHPAA as an auxin mimic that facilitates infection (Flubacher et al., 2023). In another fungus, *Ophiostoma ulmi*, 4OHPAA functions as a QS molecule that regulates morphological transitions (Berrocal et al., 2012). 3HAI is a structural isomer of the well-known plant auxin indole-3-acetic acid (IAA) and also exhibits plant growth-regulating activity, although it is less potent than IAA (Bernart & Gerwick, 1990). Finally, PAA is a well-established plant auxin (Wightman & Lightly, 1982) that has been reported to influence QS, biofilm formation, and virulence in *Pseudomonas aeruginosa* and *Burkholderia cenocepacia* (Musthafa et al., 2012; Pribytkova et al., 2014; J. Wang et al., 2013). Our transcriptomic studies indicated that the compounds are not merely metabolic overflow products in *H. volcanii* and may have broader biological roles, such as the signaling functions described above.

The crude *H. volcanii* whey-medium extract activated the *C. violaceum* CV026 biosensor, suggesting the presence of bioactive molecules. The response was strongly dependent on the growth medium, as only the whey-medium extract showed activity. *Haloferax volcanii* has previously been shown to activate *Agrobacterium tumefaciens*-based QS biosensors (Chatterjee et al., 2025; Megaw & Gilmore, 2017) and this activity could be explained by the production of DKPs (Chatterjee et al., 2025; Tommonaro et al., 2011). However, no DKPs were detected in our extract. The phenotypic effects of the identified aromatic compounds were assessed by monitoring their influences on growth and cell morphology. Under the tested conditions, none altered either phenotype, suggesting that these compounds are unlikely to represent the previously reported disk-forming signal (Chatterjee et al., 2025). Although the biosensor-active compounds in fractions D, E, and G remain unknown, they are unlikely to be the previously reported disk-forming signal either (Chatterjee et al., 2025) as addition of these fractions did not affect cell morphology.

Beyond expanding our knowledge of previously uncharacterized *H. volcanii* exometabolites and archaeal aromatic catabolism, this study demonstrates the value of bottom-up metabolite discovery for investigating (halo)archaeal biology. By combining structure elucidation with phenotypic and transcriptomic analyses, this approach can link extracellular metabolites to their biosynthetic or catabolic pathways and potential biological functions. Its broader application could provide new insights into haloarchaeal metabolism, environmental adaptation, and cell–cell communication.

## Author contributions

C.V.H.: Conceptualization, Investigation, Formal analysis, Writing – original draft. A.N.V.: Investigation (NMR). Y.G. & F.V.N.: Investigation (RNA-seq). M.L.: Investigation (GC-MS). E.P.: Resources, Supervision, Writing – review & editing. U.H.: Conceptualization, Investigation, Formal analysis, Resources, Supervision, Writing – review & editing.

## Funding

This work was supported by the Vrije Universiteit Brussel (Strategic Research Program SRP91). C.V.H. was funded by a PhD fellowship from the Research Foundation Flanders (FWO-Vlaanderen) under grant number [1SH8V24N]. U.H. is grateful for the financial support by the Vrije Universiteit Brussel grants OZR 3584 (NMR spectrometer) and OZR 3939 (LC-MS system).

## Data availability

Sequencing data of this project are available at the National Center for Biotechnology Information Gene Expression Omnibus (NCBI GEO) under the accession number GSE353683. Raw growth, HPLC and qPCR measurements are available on Zenodo https://doi.org/10.5281/zenodo.23668073.

## Notes

### Competing Interest Statement

The authors have declared no competing interest.

