## Supplemental Material for "Exometabolite Profiling Reveals Phenylacetate Catabolism in *Haloferax volcanii*"

### SUPPLEMENTARY MATERIALS – Vanden Haute *et al*., 2026

#### 1. SUPPLEMENTARY METHODS:

##### *Modeling of growth*

Growth curves were analyzed in R [4.3.2] using the “growthrates” package [0.8.4]. For each growth medium, a Baranyi growth model was fitted separately to each of three biological replicates using log-transformed residuals. Measurements after a sustained decline in optical density were excluded as the model does not account for the death phase. The model was used to estimate the maximum specific growth rate ($\mu_{\max}$), carrying capacity ($K$) and initial physiological-state parameter ($h_0$). Lag-phase duration was calculated as $\lambda = h_0/\mu_{\max}$ and doubling time as $t_d = \ln(2)/\mu_{\max}$. Model fits were evaluated by visual inspection, $R^2$ and deviance. A full report of the estimated parameters for each biological replicate can be found in Supplementary Table S2. Growth parameters in text are reported as mean ± standard deviation of the three biological replicates. For visualization, replicate-specific model predictions were generated over a time grid with 0.1 h intervals. Individual fitted curves, their average and observations were displayed together.

##### *Organic synthesis of* N*-Ac-d/l-Phe*

d/l-Phenylalanine (825 mg, 5 mmol, 1.0 equiv.) was suspended in $NaHCO_3$-solution (15 mL, 5% in water) and the suspension was cooled to 0 °C. Acetic anhydride (0.57 mL, 6 mmol, 1.2 equiv.) was added dropwise and the resulting suspension was stirred for 3 h at 0 °C. Hydrochloric acid (6 M) was added until pH 2 was reached and the solution was stored overnight at 4 °C. The crystals that had formed were collected by filtration, washed with cold water and dried under high vacuum. A second crop of crystals was obtained from the same solution after two more days. Together, this provided *N*-Ac-d/l-Phe (477 mg, 2.3 mmol, 46%) as colorless crystals.

$^1H$ NMR (400 MHz, DMSO-$d_6$, 298 K): δ = 12.65 (br s, 1H), 8.18 (d, $^3J$ = 8.1 Hz, 1H), 7.31-7.17 (m, 5H), 4.40 (ddd, $^3J$ = 9.6 Hz, $^3J$ = 8.1 Hz, $^3J$ = 4.9 Hz, 1H), 3.03 (dd, $^2J$ = 13.8 Hz, $^3J$ = 4.9 Hz, 1H), 2.83 (dd, $^2J$ = 13.8 Hz, $^3J$ = 9.6 Hz, 1H), 1.77 (s, 3H).

APT NMR (101 MHz, DMSO-$d_6$, 298 K): δ = 173.2, 169.2, 137.7, 129.0, 128.2, 126.4, 53.5, 36.8, 22.3.

MS ($ESI^+$): calculated for $C_{11}H_{14}NO_3^+$ $[M+H]^+$: 208.0968, found 208.1004.

##### ***Gene expression analysis using RT-qPCR***

Specific primers for quantitative RT-PCR (RT-qPCR) were designed using Primer3 [1] (Supplementary Table S1). For each primer pair, amplification efficiency and primer specificity were verified employing a 10-fold dilution series of gDNA as a template. RT-qPCR reactions were performed with GoTaq qPCR Master Mix (Promega) and 10 µM of each primer in a CFX96 Real-Time System (Bio-Rad). Each condition was analyzed using three biological replicates, each with two technical replications. The following thermal cycling program was performed: 3 min at 95°C followed by 40 cycles of 10 s at 95°C and 30 s at 55°C. The Pfaffl method[2] was used to calculate relative gene expression ratios . As a housekeeping gene, *ffs* (HVO_3075) was used in the comparison between the stationary and exponential phases in whey medium and *tbp* (HVO_0158) was used in the comparison of PAA-min to Hv-min medium. HK genes were selected based on their stability in the investigated conditions rather than their amplification efficiencies. Statistical analysis (Prism 11 software, GraphPad) was performed by averaging technical replicates and comparing the resulting groups of three biological replicates by means of an unpaired Student’s t-test. Normality of the data was verified using a Shapiro–Wilk test.

##### ***Gene expression analysis using RNA-seq***

The quality of the input total RNA was assessed using the Fragment Analyzer HS RNA Kit (Agilent Technologies), and RNA concentration was determined using the Quant-iT RiboGreen RNA Assay (Thermo Fisher Scientific). For each sample, 2 µg of total RNA was subjected to ribosomal RNA depletion using the riboPOOL PAN-Archaea kit (siTOOLs Biotech), followed by purification using the corresponding riboPOOL bead purification module. Sequencing libraries were prepared from the depleted RNA using the Watchmaker RNA Library Prep Kit (Watchmaker Genomics) with Elevate adapters and Unique Dual Primer Set A (Element Biosciences), targeting an insert size of approximately 300 bp. Libraries were PCR-amplified for 9 cycles and purified using AMPure XP beads (Beckman Coulter).

---

[1] Untergasser, A., Cutcutache, I., Koressaar, T., Ye, J., Faircloth, B. C., Remm, M., & Rozen, S. G. (2012). Primer3-new capabilities and interfaces. *Nucleic Acids Research*, *40*(15), e115. https://doi.org/10.1093/nar/gks596

[2] Pfaffl, M. W. (2001). A new mathematical model for relative quantification in real-time RT-PCR. *Nucleic Acids Research*, *29*(9), e45. https://doi.org/10.1093/NAR/29.9.E45

The amplified libraries were size-selected using a 2% E-Gel EX agarose gel (Thermo Fisher Scientific) and recovered using the Zymoclean Gel DNA Recovery Kit (Zymo Research). Library fragment size distributions were assessed using the Fragment Analyzer NGS High Sensitivity Kit (Agilent Technologies), and library concentrations were determined by qPCR using the ‘qPCR Procedure for Element Elevate Library Prep Workflow’ (Element Biosciences). Libraries were pooled in equimolar proportions, supplemented with 2% PhiX, and sequenced in paired-end 75-bp mode on an AVITI sequencing system (Element Biosciences).

Raw sequencing reads were inspected using FastQC (v0.15.2) to evaluate read quality and length. Potential contamination was assessed using FastQ Screen (v0.15.3) against a reference panel comprising genomes of common laboratory organisms. Adapter sequences were removed using cutadapt (v5.2), with reads containing ambiguous bases or failing a minimum Phred quality score of 20 filtered out. The quality of the remaining reads was reassessed using FastQC.

For each sample, the remaining reads were aligned to the *Haloferax volcanii* DS2 reference genome (NCBI accession GCA_000025685.1; ASM2568v1) using Bowtie2 (v2.5.5). Gene-level expression counts were generated using featureCounts (v2.1.1).

Differential gene expression analysis was performed in R (v4.5.3) using edgeR (v4.6.3). For each pairwise comparison, lowly expressed genes were removed using the `filterByExpr()` function. Library sizes were normalized using the trimmed mean of M-values (TMM) method, and differential expression was assessed using the quasi-likelihood F-test. P values were adjusted for multiple testing using the Benjamini–Hochberg procedure.

### 2. SUPPLEMENTARY INFORMATION – LCMS and NMR data

#### *Nuclear magnetic resonance (NMR) spectroscopy*

NMR spectra were measured on a Bruker Avance Neo 400 spectrometer or a Bruker AV800 spectrometer equipped with a TCI cryoprobe. The NMR data were processed and analyzed in TopSpin 3.6 and/or in 4.0.9 (Bruker). Chemical shifts δ in $^{1}H$ and $^{13}C$ NMR spectra are noted in ppm and calibrated based on residual solvent signals (acetonitrile-$d_3$: δH = 1.94 ppm, δC = 118.3 ppm; $CD_2Cl_2$/methylene chloride-$d_2$: δH = 5.32 ppm, δC = 54.0 ppm, DMSO-$d_6$: δH = 2.50 ppm, δC = 39.5 ppm).

#### *Liquid chromatography-mass spectrometry (LC-MS)*

Liquid chromatography-mass spectrometry with electrospray ionization was recorded on a Waters Synapt XS platform instrument connected to a Waters UPLC system (Acquity Premier System consisting of four parts: the Binary Solvent Manager, Sample Manager FTN, Column Manager and PDA eλ Detector). Samples were first separated by chromatography (column: AcquityTM Premier, Peptide CSH C18 130 Å, 1.7µm, 2.1 x 100 mm; solvent system: 0.1% formic acid in water (A) and 0.1% formic acid in acetonitrile (B); gradient: going from 1% to 99% of B over 10 minutes with a flow rate of 0.4 ml/min) before being inserted into the mass spectrometer. Mass spectra were acquired using a LockSpray Exact Mass Ionization ESI source using leucine enkephalin as the reference mass.

#### *Spectroscopic data of compounds after isolation*

##### 4-Hydroxybenzoic acid (A)

$^{1}H$ NMR (800 MHz, DMSO-$d_6$, 298 K): δ = 12.40 (br s, 1H), 10.21 (s, 1H), 7.80-7.76 (m, 2H), 6.83-6.80 (m, 2H).
DEPTQ NMR (201 MHz, DMSO-$d_6$, 298 K): δ = 167.1, 161.6, 131.5, 121.3, 115.1.
MS ($ESI^{-}$): calculated for $C_7H_5O_3^{-}$ $[M-H]^{-}$: 137.0244, found 137.0266.

##### 4-Hydroxyphenylacetic acid (B)

$^{1}H$ NMR (800 MHz, MeCN-$d_3$, 298 K): δ = 7.11-7.06 (m, 2H), 6.77-6.72 (m, 2H), 3.49 (s, 2H).
DEPTQ NMR (201 MHz, MeCN-$d_3$, 298 K): δ = 173.7, 156.9, 131.5, 126.9, 116.1, 40.3.
MS ($ESI^{-}$): calculated for $C_8H_7O_3^{-}$ $[M-H]^{-}$: 151.0401, found 151.0405.

##### *N*-Acetylphenylalanine (C)

$^{1}H$ NMR (800 MHz, $CD_2Cl_2$, 298 K): δ = 7.33-7.30 (m, 2H), 7.28-7.25 (m, 1H), 7.20-7.18 (m, 2H), 5.92 (s, br, 1H) 4.74 (dd, $^{3}J$ = 12.6 Hz, $^{3}J$ = 6.9 Hz, 1H), 3.23 (dd, $^{2}J$ = 14.0 Hz, $^{3}J$ = 5.7 Hz, 1H), 3.09 (dd, $^{2}J$ = 14.0 Hz, $^{3}J$ = 6.9 Hz, 1H), 1.95 (s, 3H).
DEPTQ NMR (201 MHz, $CD_2Cl_2$, 298 K): δ = 129.8, 129.2, 127.7, 37.4, 23.3 (based on HMBC additionally: 171.6, 136.8, 54.5; one carbon invisible).
MS ($ESI^{-}$): calculated for $C_{11}H_{12}NO_3^{-}$ $[M-H]^{-}$: 206.0823, found 206.0805.

##### 3-Phenyllactic acid (D)

$^1H$ NMR (400 MHz, $CD_2Cl_2$, 298 K): δ = 7.34-7.30 (m, 2H), 7.29-7.24 (m, 3H), 4.50 (dd, $^3J$ = 7.6 Hz, $^3J$ = 4.1 Hz, 1H), 3.21 (dd, $^2J$ = 14.0 Hz, $^3J$ = 4.1 Hz, 1H), 3.09 (dd, $^2J$ = 14.0 Hz, $^3J$ = 7.6 Hz, 1H).
DEPTQ NMR (201 MHz, $CD_2Cl_2$, 298 K): δ = 130.1, 129.1, 71.6, 40.7 (based on HMBC additionally: 136.9, 127.5; one carbon invisible).
MS ($ESI^-$): calculated for $C_9H_9O_3^-$ $[M-H]^-$: 165.0557, found 165.0567.

##### 3-(Hydroxyacetyl)-indole (E)

$^1H$ NMR (800 MHz, DMSO-$d_6$, 298 K): δ = 11.96 (br s, 1H), 8.37-8.33 (m, 1H), 8.19-8.15 (m, 1H), 7.50-7.46 (m, 1H), 7.24-7.17 (m, 2H), 4.94-4.90 (m, 1H), 4.60-4.56 (m, 2H).
$^{13}C$ NMR signals based on HSQC and HMBC data in DMSO-$d_6$: 194.3, 136.1, 133.2, 125.5, 122.6, 121.6, 121.0, 113.2, 112.1, 65.1.
MS ($ESI^-$): calculated for $C_{10}H_8NO_2^-$ $[M-H]^-$: 174.0561, found 174.0565.

##### *N*-Acetyltryptophane (F)

$^1H$ NMR (800 MHz, MeCN-$d_3$, 298 K): δ = 9.18 (br s, 1H), 7.58-7.56 (m, 1H), 7.40-7.38 (m, 1H), 7.15-7.10 (m, 2H), 7.07-7.04 (m, 1H), 6.67-6.63 (m, br, 1H), 4.64-4.60 (m, 1H), 3.27 (dd, $^2J$ = 14.9 Hz, $^3J$ = 5.4 Hz, 1H), 3.13 (dd, $^2J$ = 14.9 Hz, $^3J$ = 7.6 Hz, 1H), 1.84 (s, 3H).
$^{13}C$ NMR signals based on HSQC and HMBC data in MeCN-$d_3$: 173.5, 171.1, 136.3, 128.5, 124.6, 122.5, 119.9, 119.4, 112.3, 110.9, 54.1, 27.9 (one carbon not identified).
MS ($ESI^-$): calculated for $C_{13}H_{13}N_2O_3^-$ $[M-H]^-$: 245.0932, found 245.0900.

##### Phenylacetic acid (H)

$^1H$ NMR (400 MHz, DMSO-$d_6$, 298 K): δ = 7.33-7.28 (m, 2H), 7.27-7.21 (m, 3H), 3.55 (s, 2H).
APT NMR (101 MHz, DMSO-$d_6$, 298 K): δ = 172.7, 135.1, 129.3, 128.2, 126.6, 40.8.
MS ($ESI^-$): calculated for $C_8H_7O_2^-$ $[M-H]^-$: 135.0452, found 135.0444.

### 4-Hydroxybenzoic acid (commercial reference)

$^1H$ NMR (400 MHz, DMSO-$d_6$)

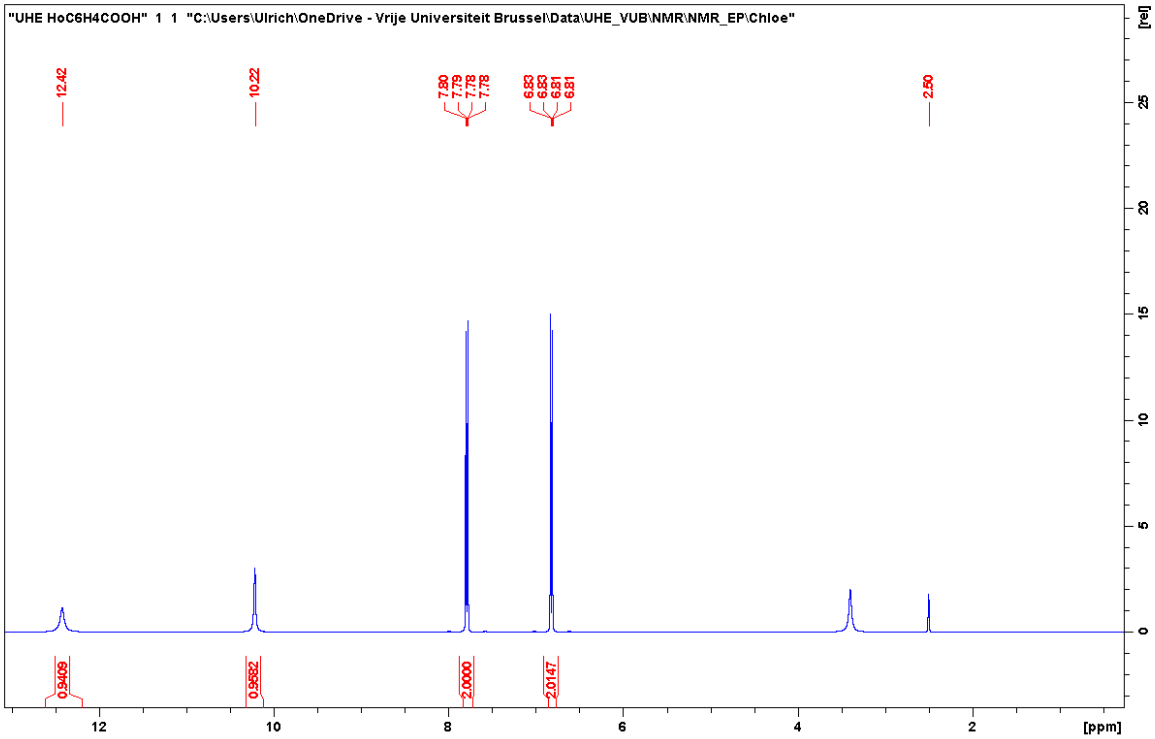


APT NMR (101 MHz, DMSO-$d_6$)

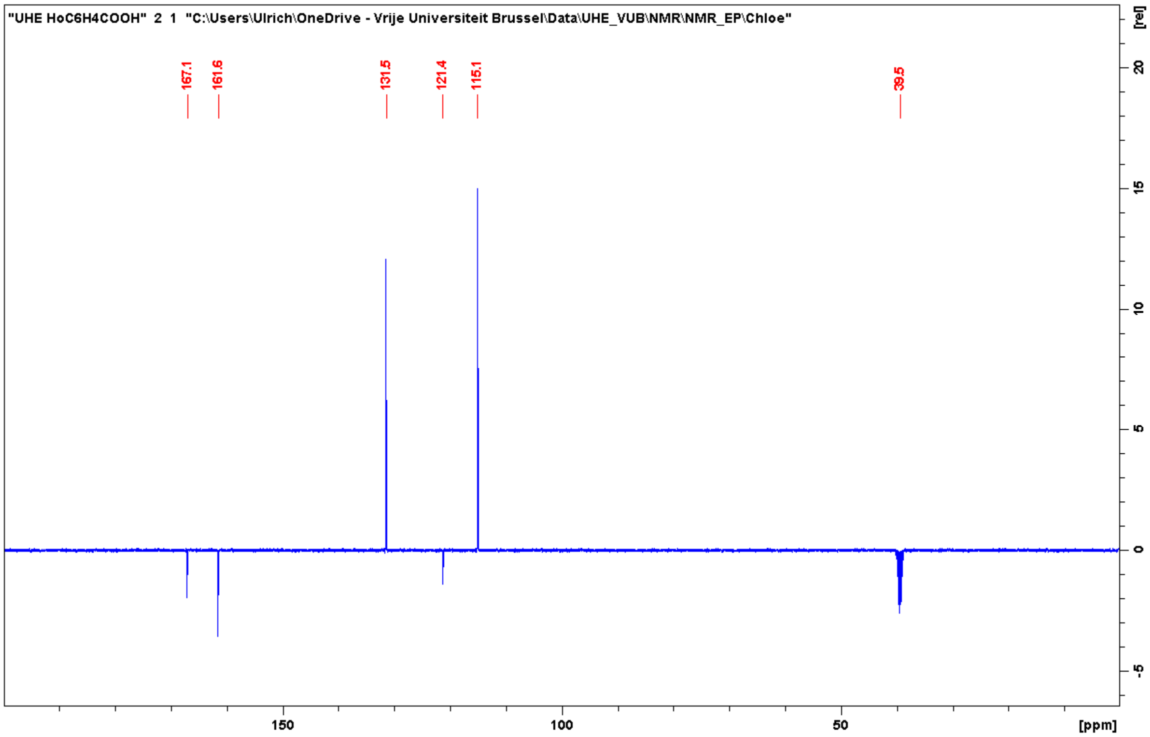

### 4-Hydroxybenzoic acid (*H. volcani* extract)

#### $^1H$ NMR (800 MHz, DMSO-$d_6$)

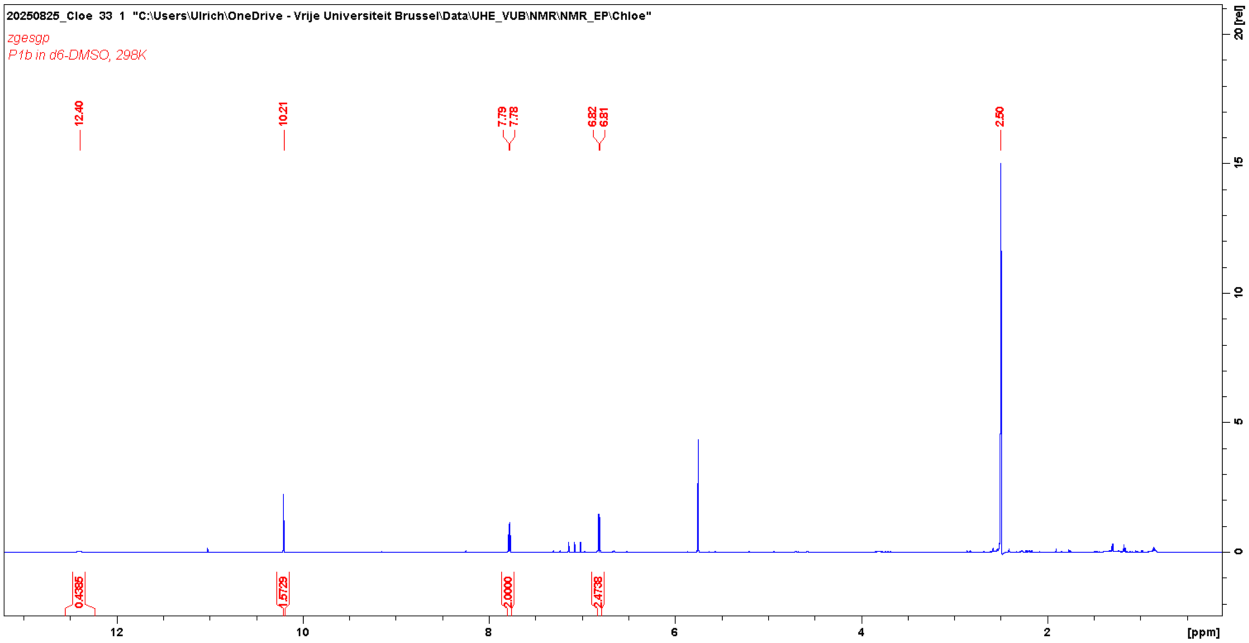


#### DEPTQ NMR (201 MHz, DMSO-$d_6$)

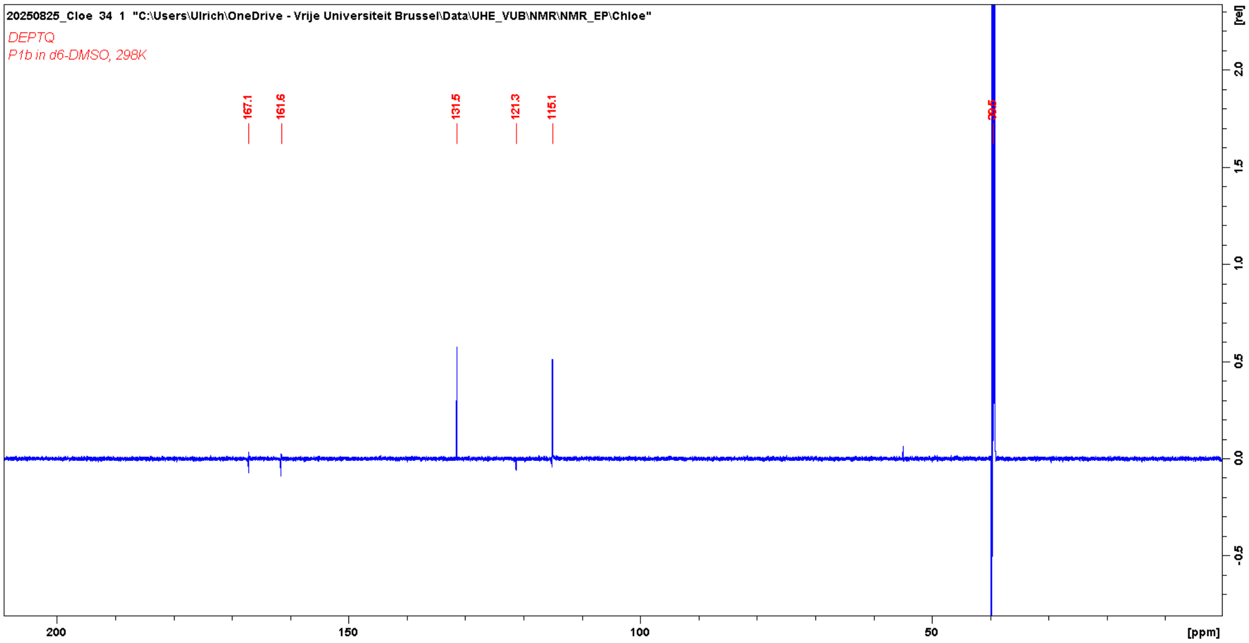

MS-Spectrum (ESI negative, LC-MS)

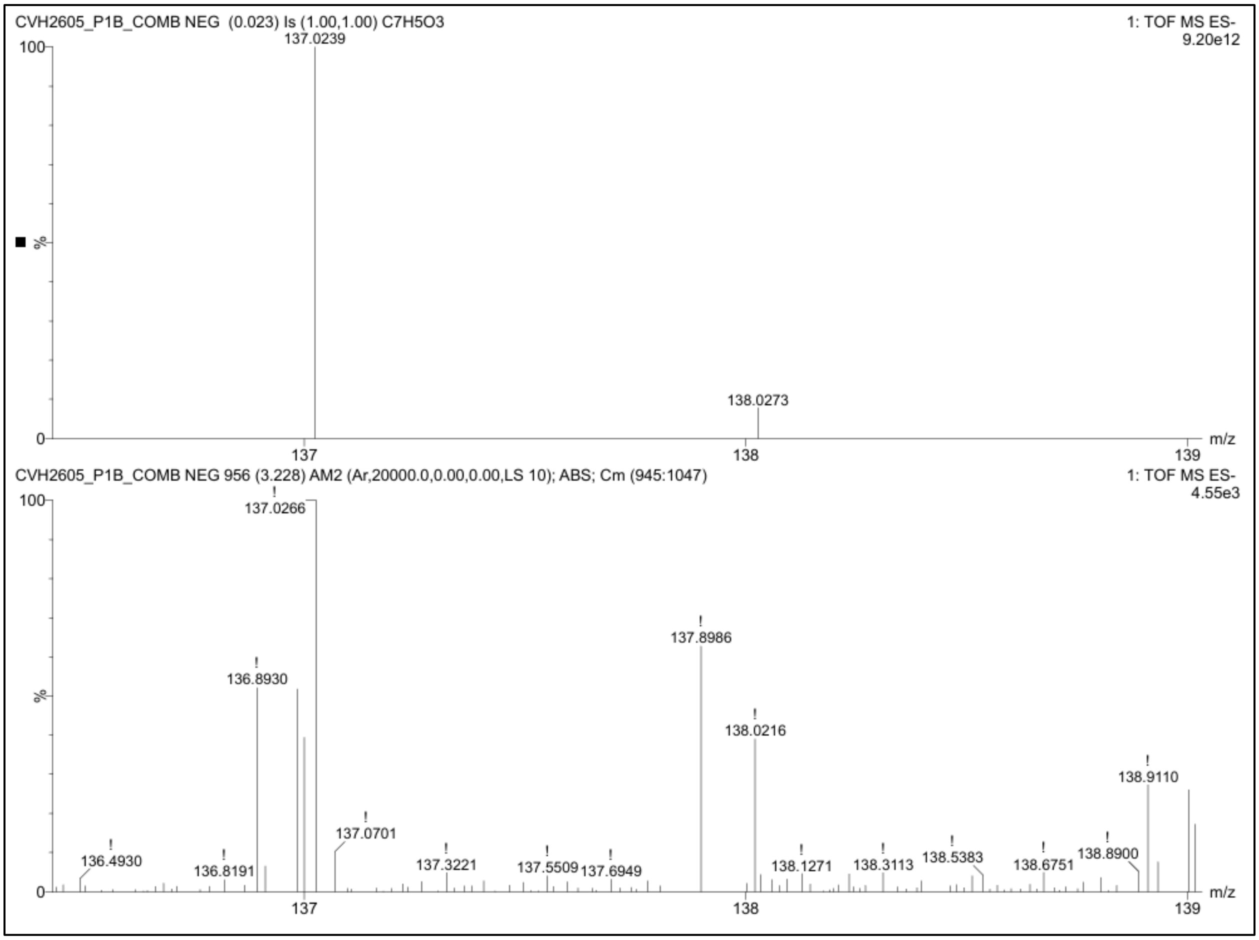

### 4-Hydroxyphenylacetic acid (commercial reference)

$^1H$ NMR (400 MHz, $MeCN\text{-}d_3$)

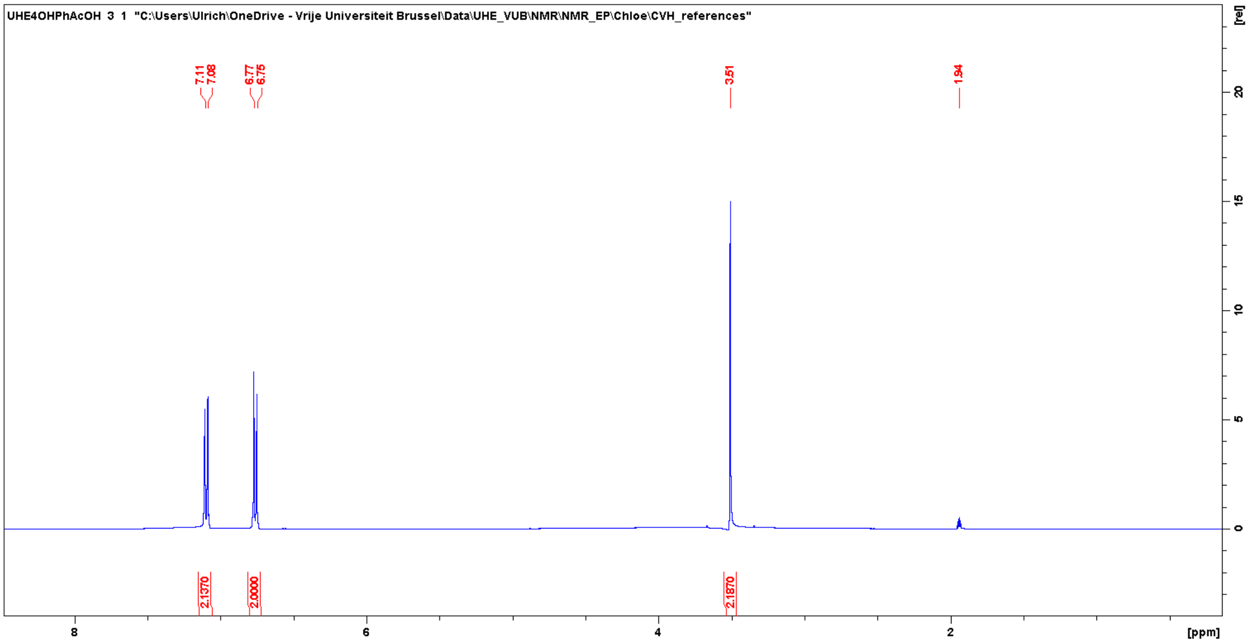


APT NMR (101 MHz, $MeCN\text{-}d_3$)

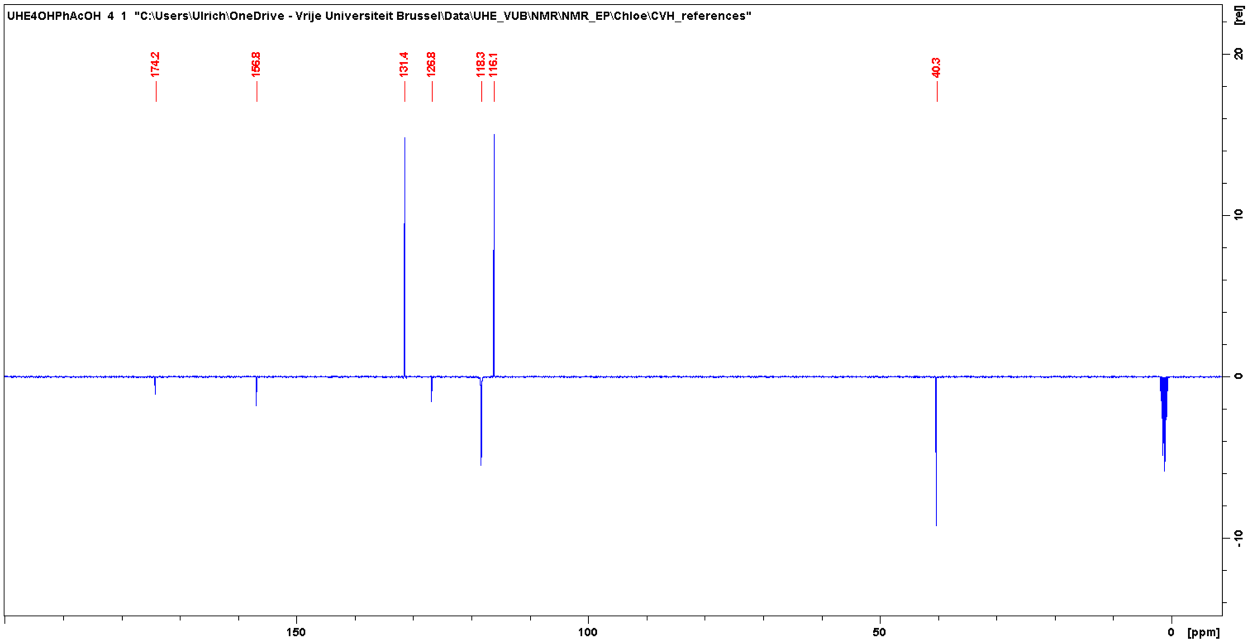

### 4-Hydroxyphenylacetic acid (*H. volcani* extract)

$^1H$ NMR (800 MHz, MeCN-$d_3$)

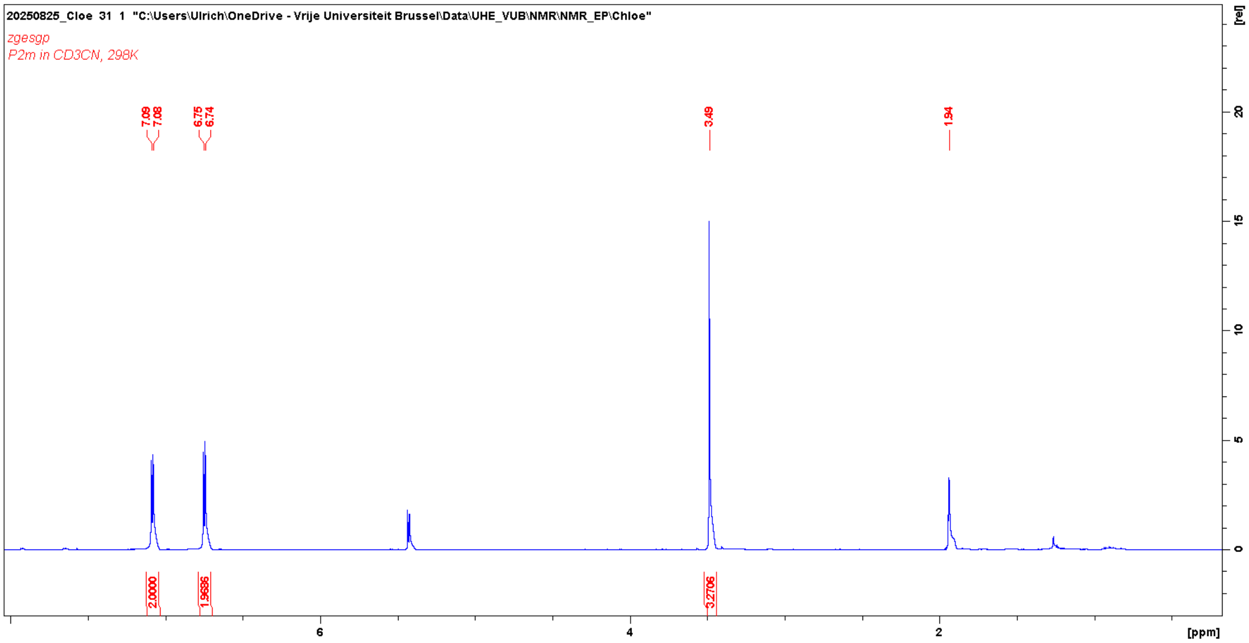


DEPTQ NMR (201 MHz, MeCN-$d_3$)

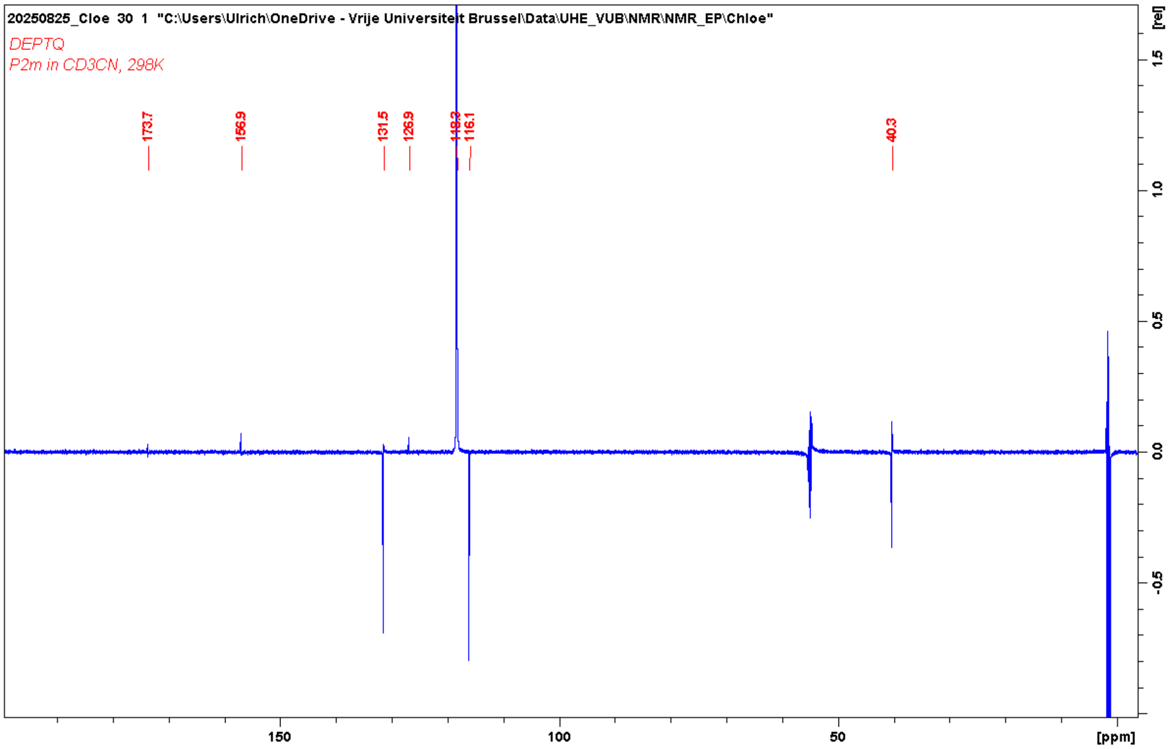

### MS-Spectrum (ESI negative, LC-MS)

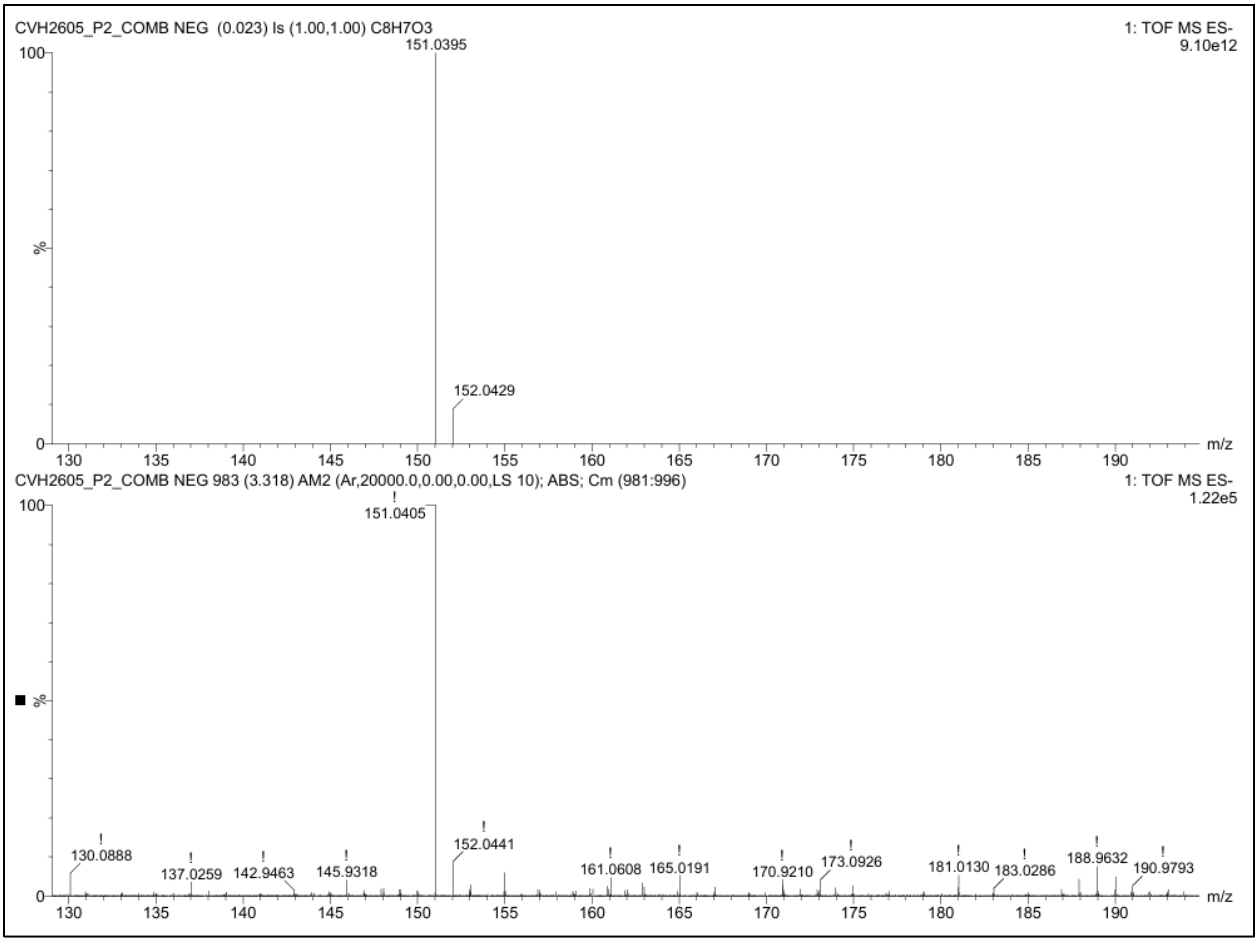

#### *N*-Acetylphenylalanine (synthetic reference)

$^1H$ NMR (400 MHz, DMSO-$d_6$)

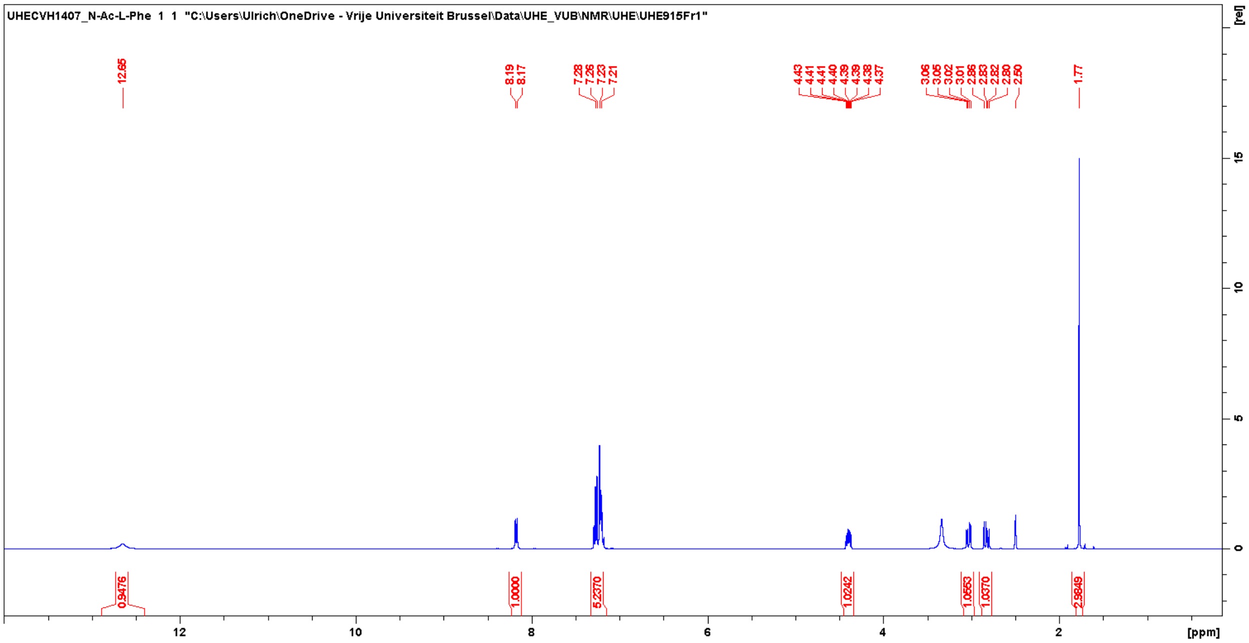


APT NMR (101 MHz, DMSO-$d_6$)

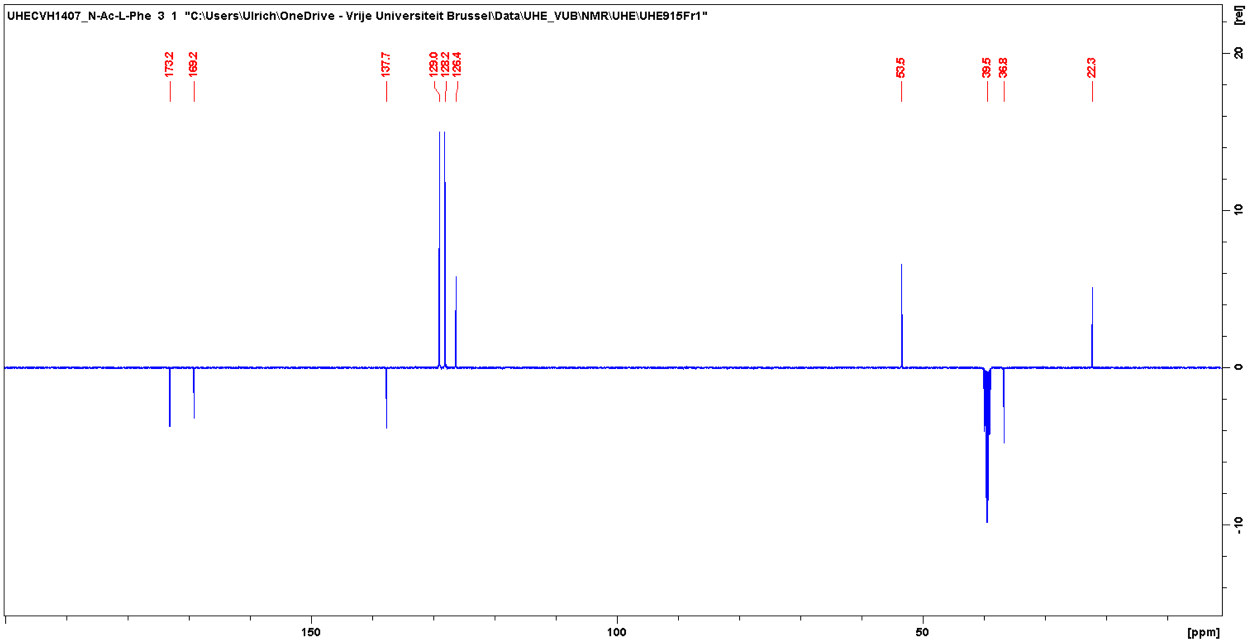

$^1H$ NMR (800 MHz, $CD_2Cl_2$)

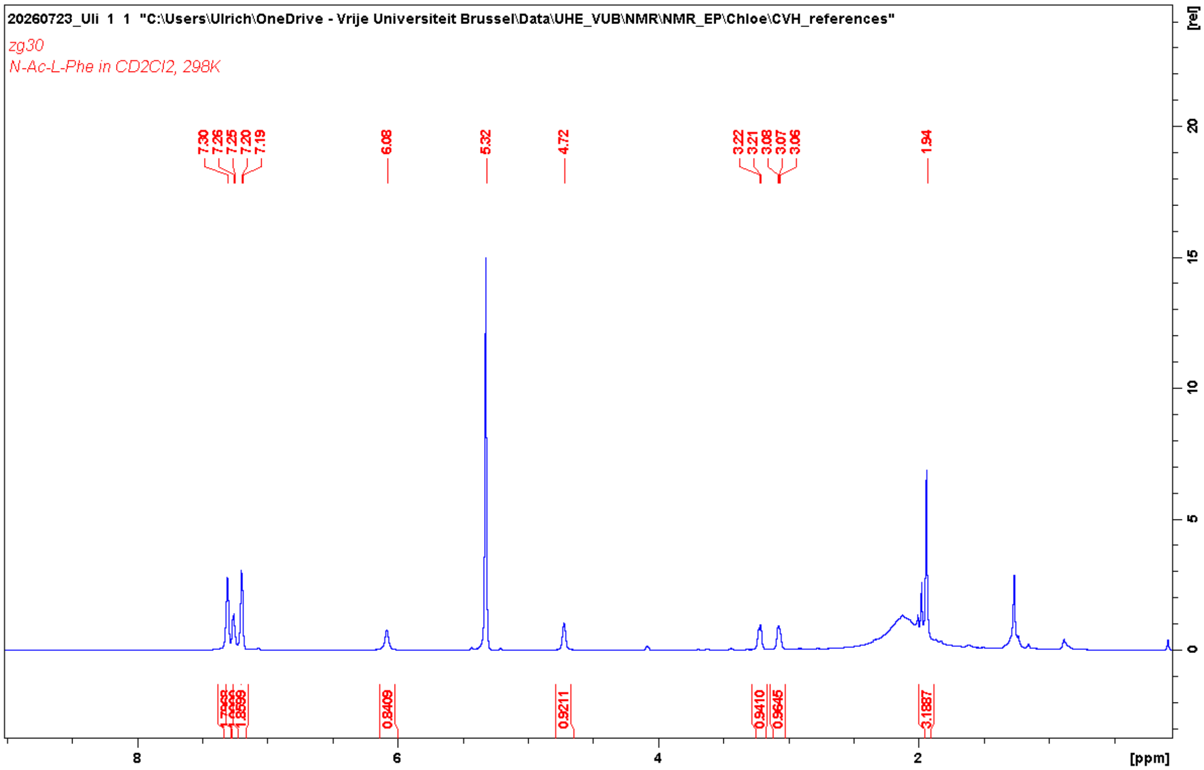


DEPTQ NMR (201 MHz, $CD_2Cl_2$)

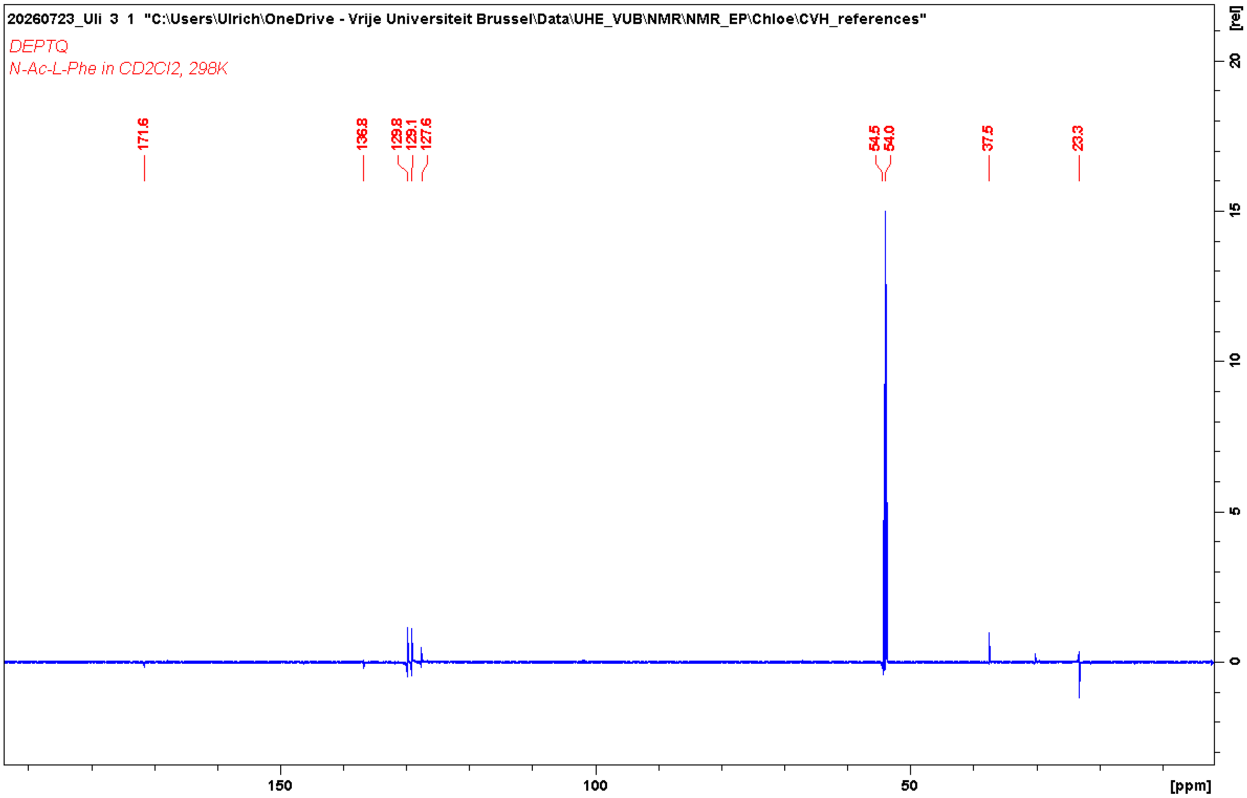

#### *N*-Acetylphenylalanine (*H. volcani* extract)

$^1H$ NMR (800 MHz, $CD_2Cl_2$)

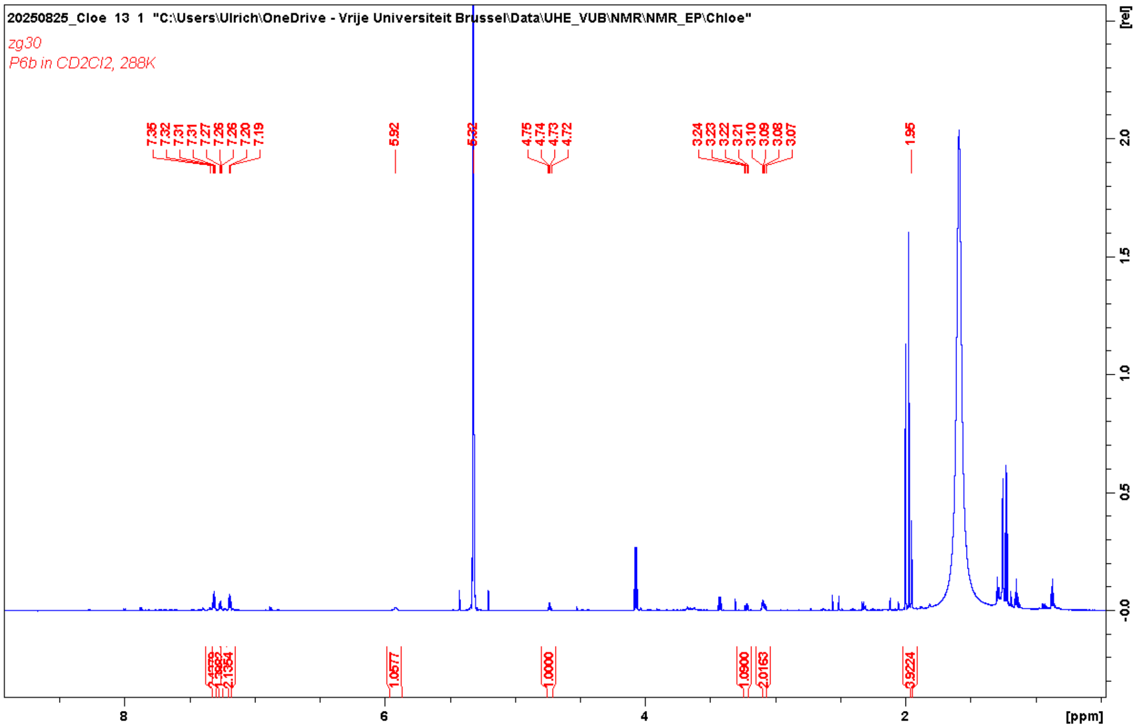


DEPTQ NMR (201 MHz, $CD_2Cl_2$)

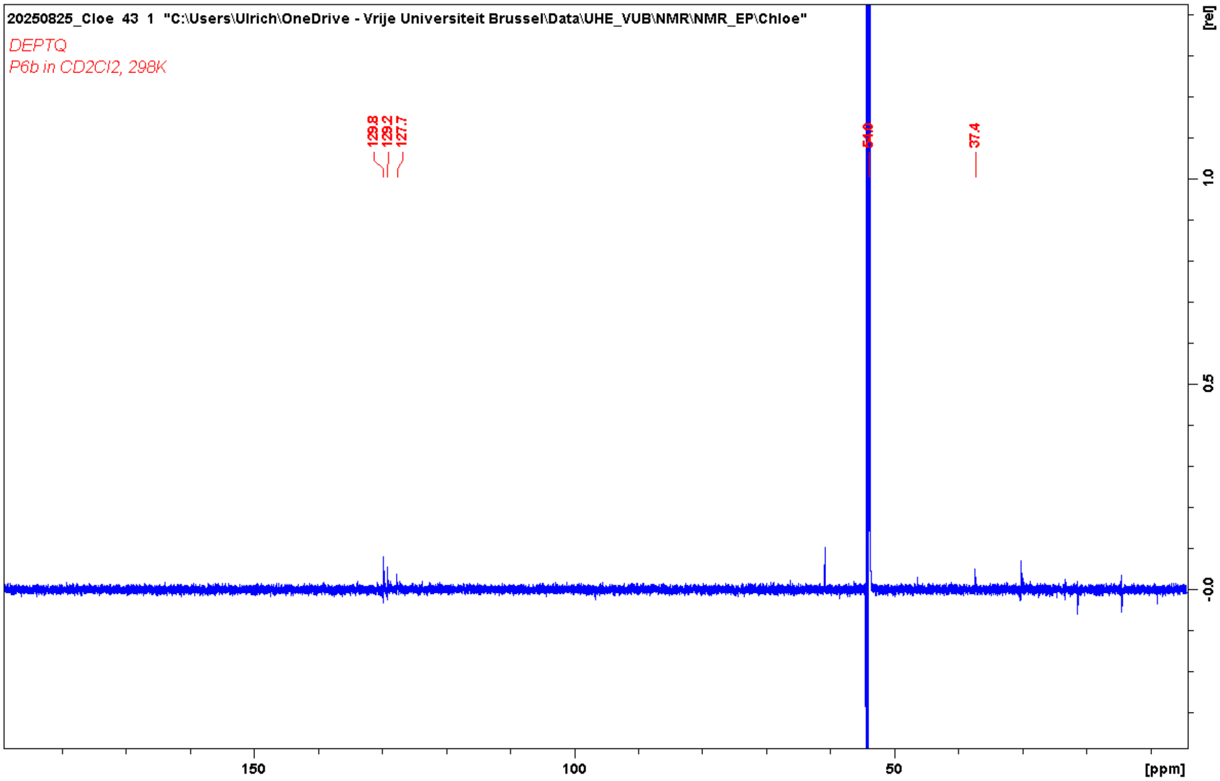

MS-Spectrum (ESI negative, LC-MS)

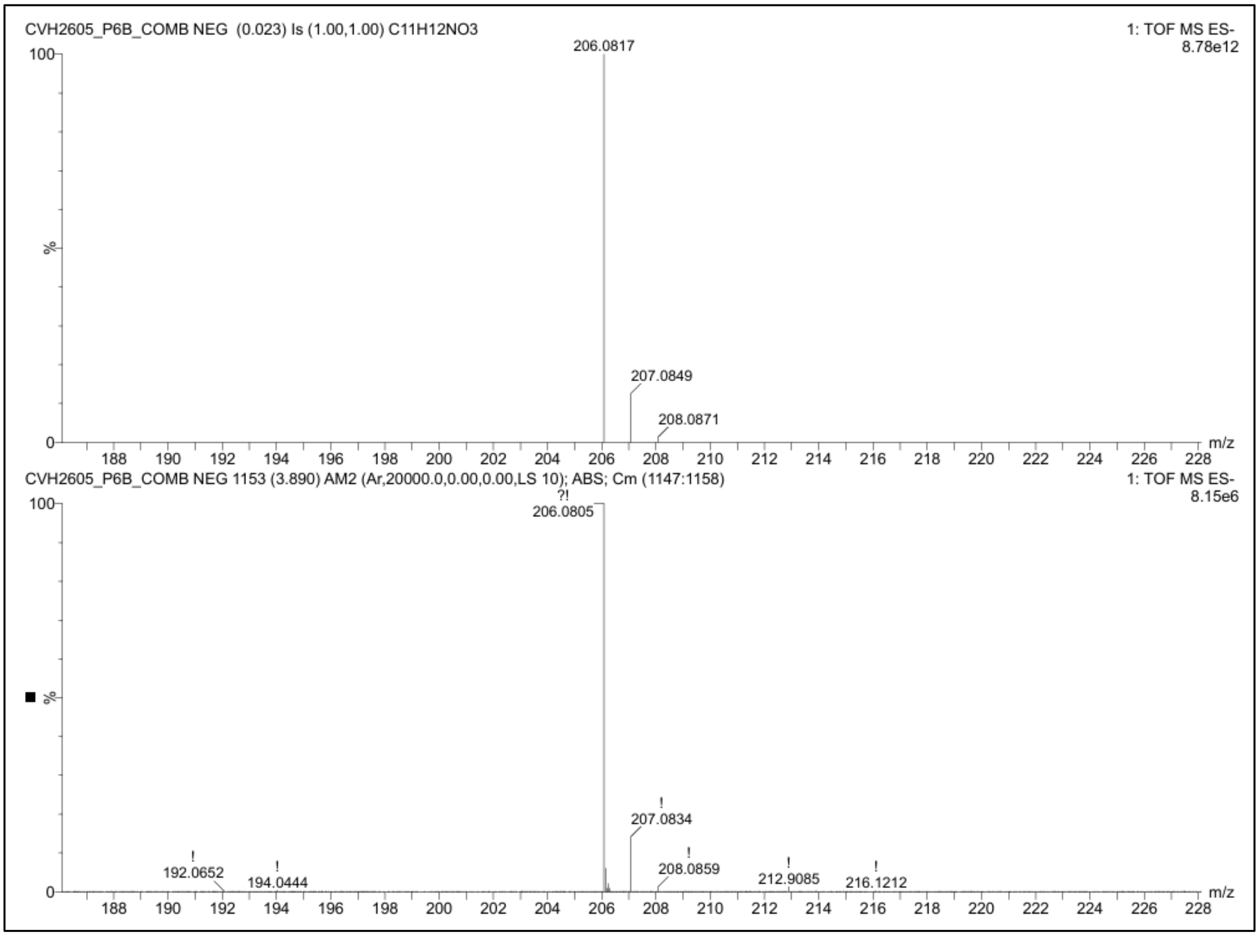

#### 3-Phenyllactic acid (commercial reference)

$^1H$ NMR (400 MHz, $CD_2Cl_2$)

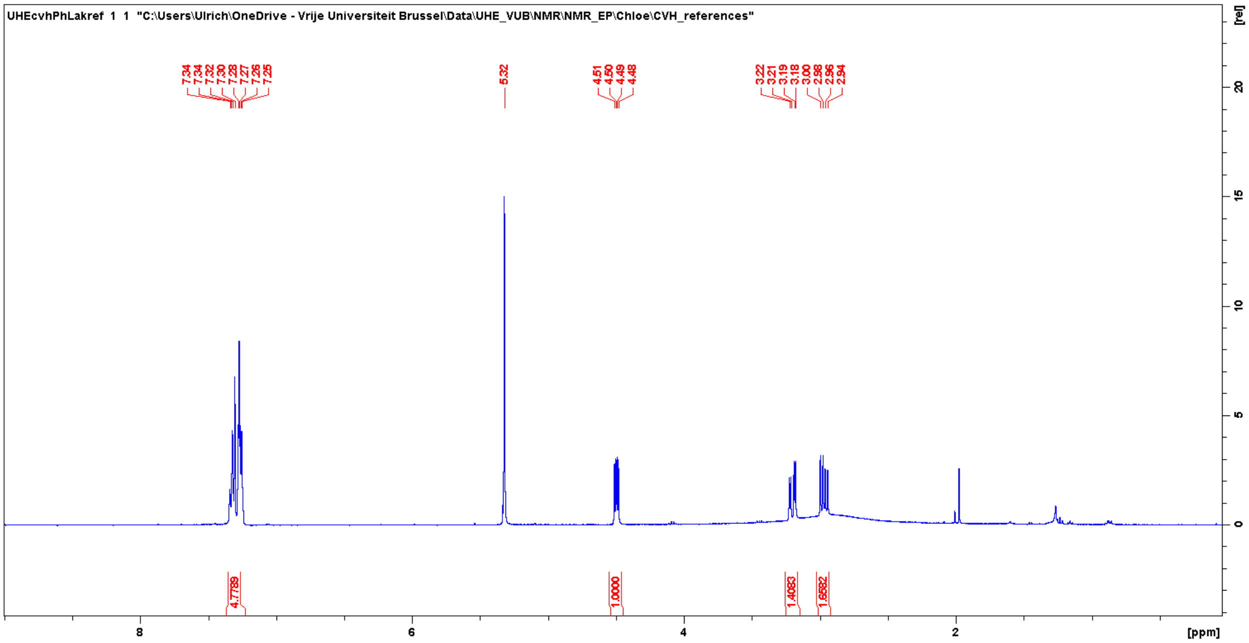


APT NMR (101 MHz, $CD_2Cl_2$)

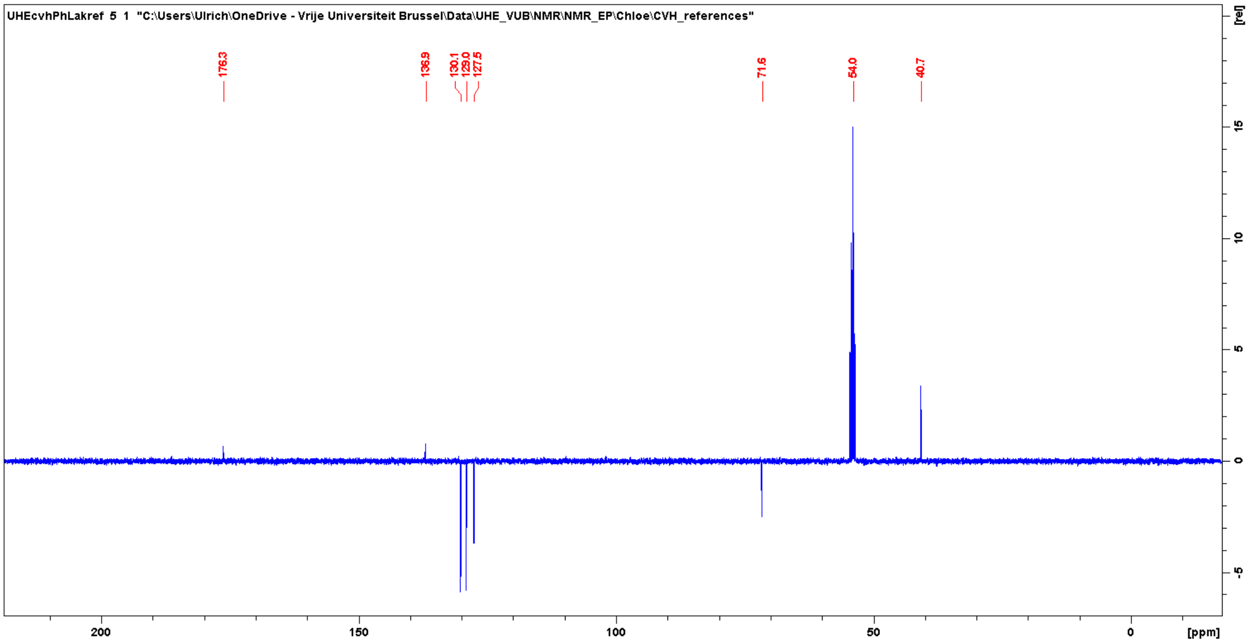

#### 3-Phenyllactic acid (*H. volcani* extract)

$^1H$ NMR (400 MHz, $CD_2Cl_2$)

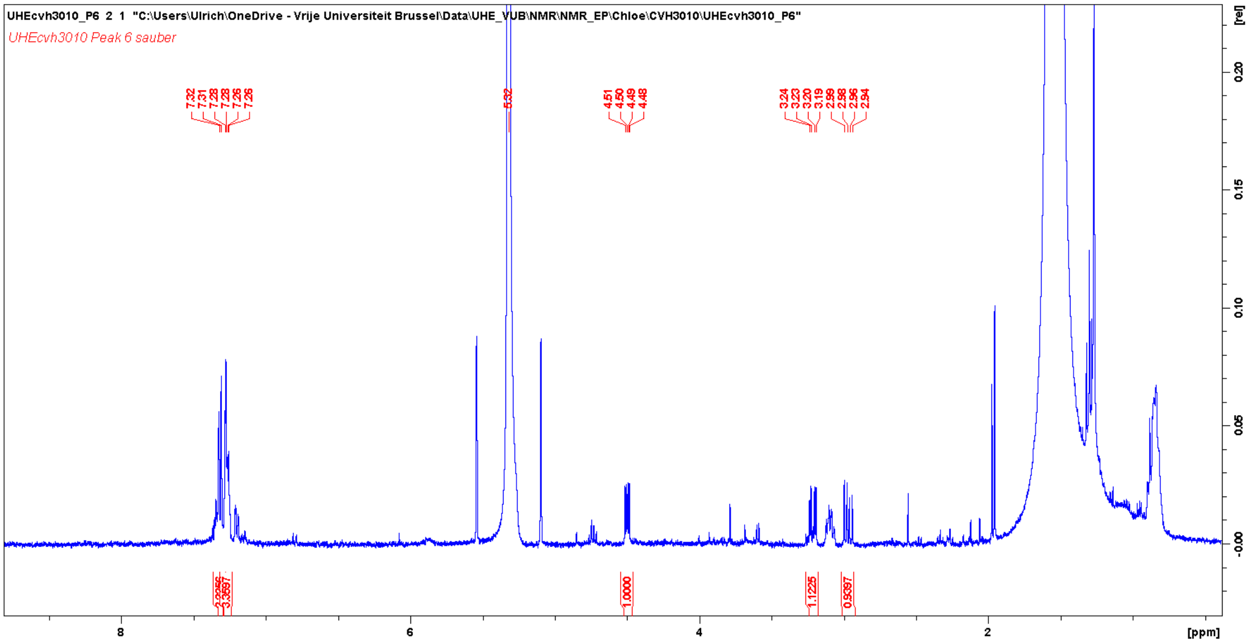


DEPTQ NMR (201 MHz, $CD_2Cl_2$)

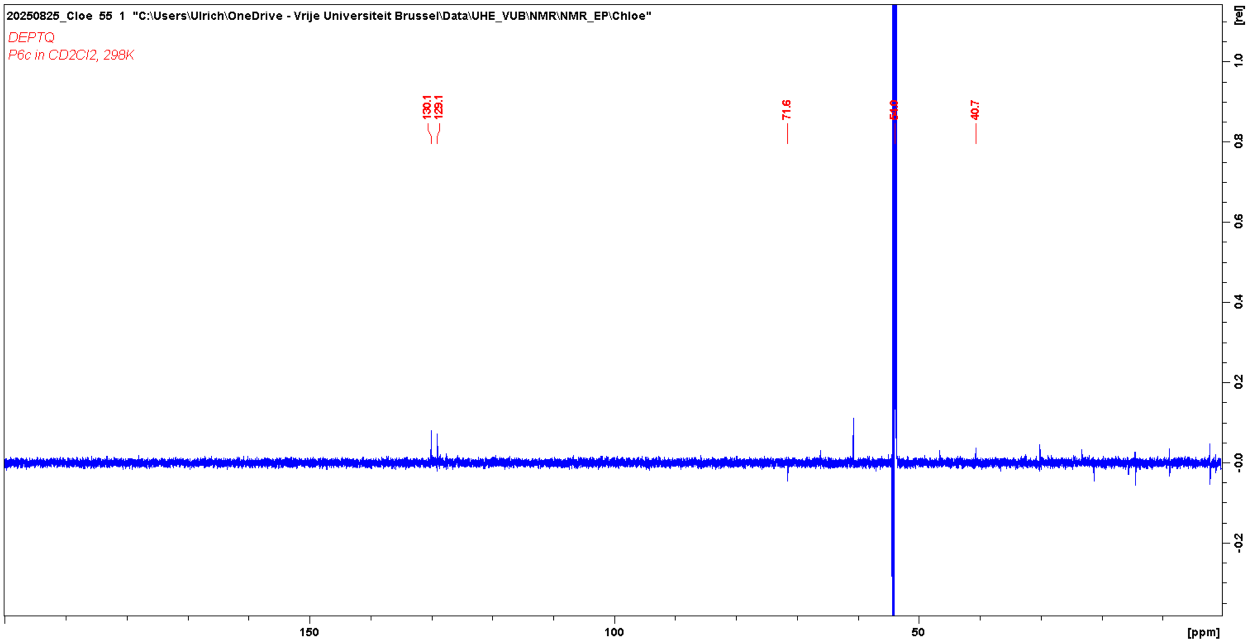

MS-Spectrum (ESI negative, LC-MS)

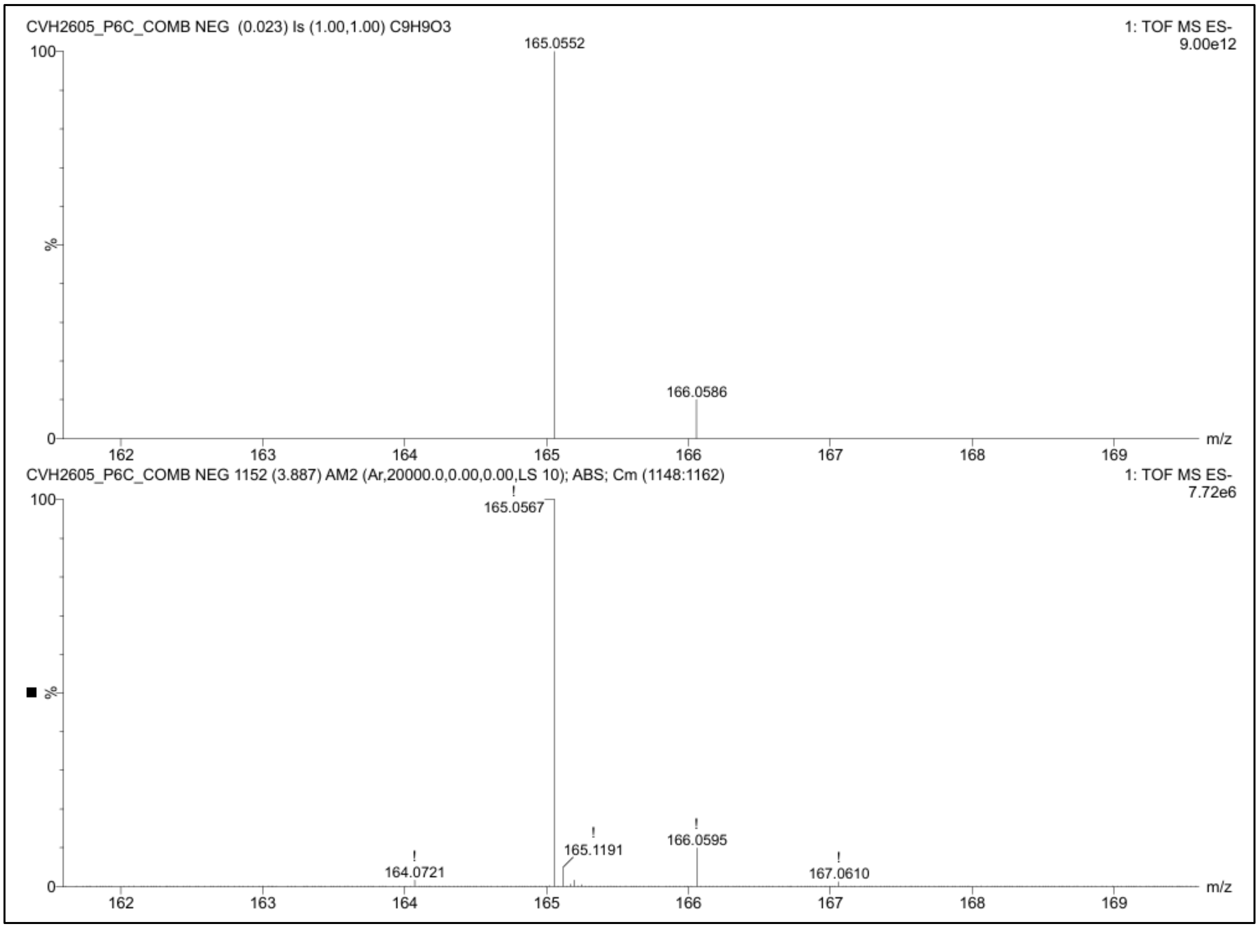

### 3-(Hydroxyacetyl)-indole (commercial reference)

$^1H$ NMR (400 MHz, DMSO-$d_6$)

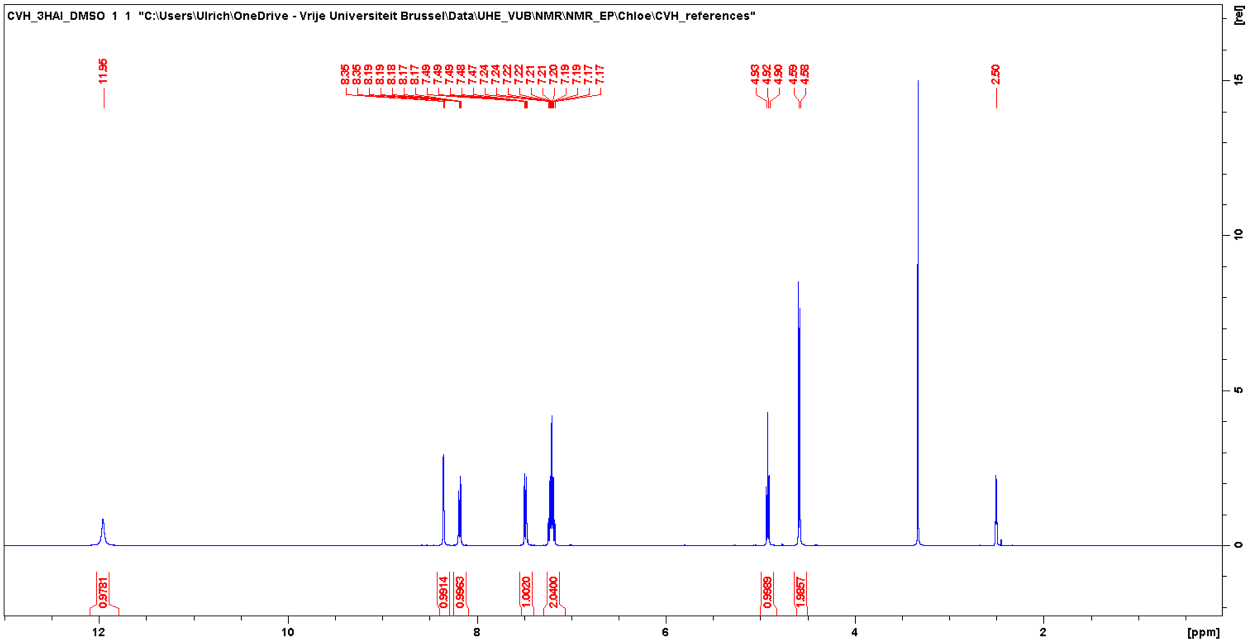


APT NMR (101 MHz, DMSO-$d_6$)

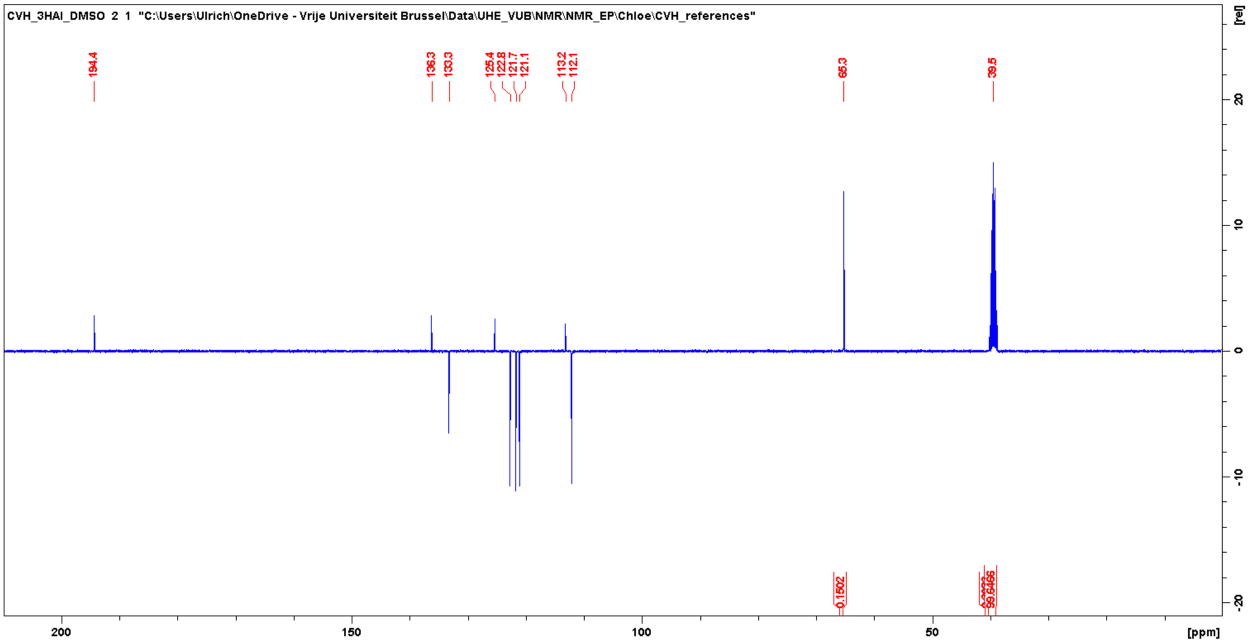

#### 3-(Hydroxyacetyl)-indole (*H. volcani* extract)

$^1H$ NMR (800 MHz, DMSO-$d_6$)

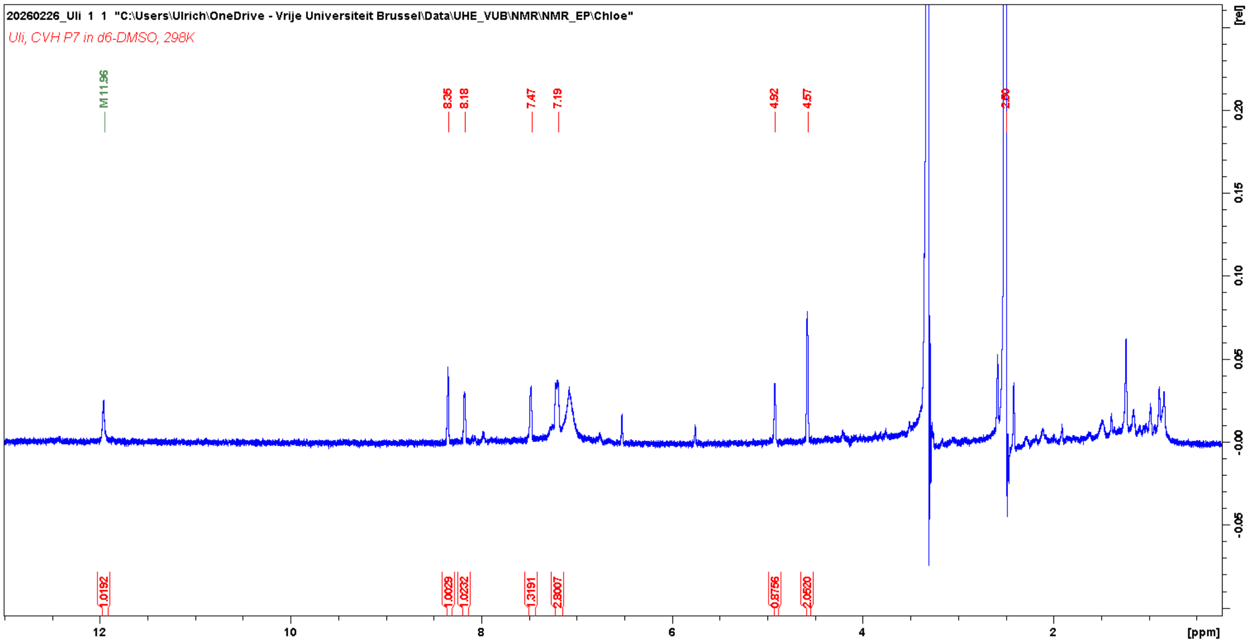

### MS-Spectrum (ESI negative, LC-MS)

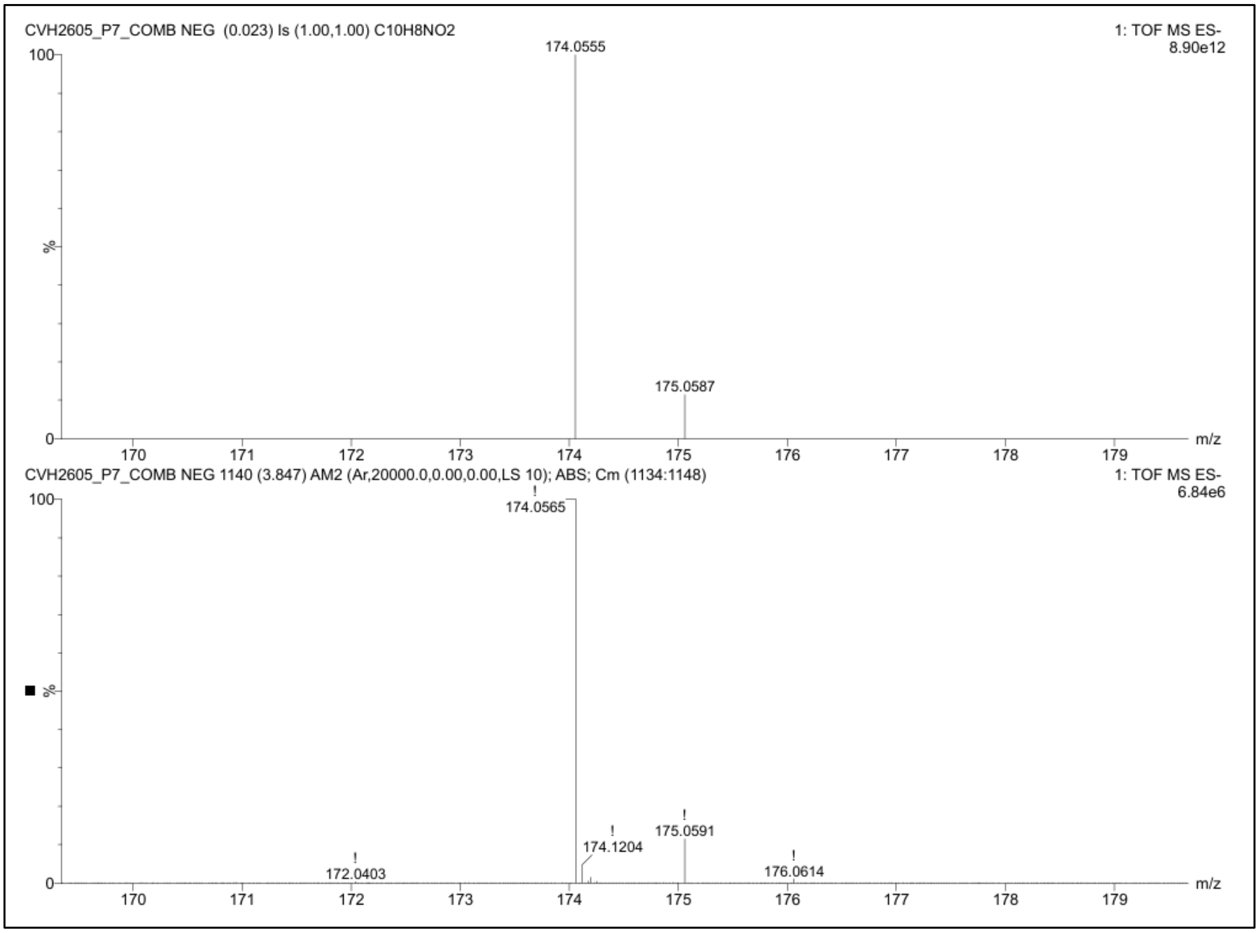

### *N*-Acetyltryptophane (commercial reference)

#### $^1H$ NMR (400 MHz, MeCN-$d_3$)

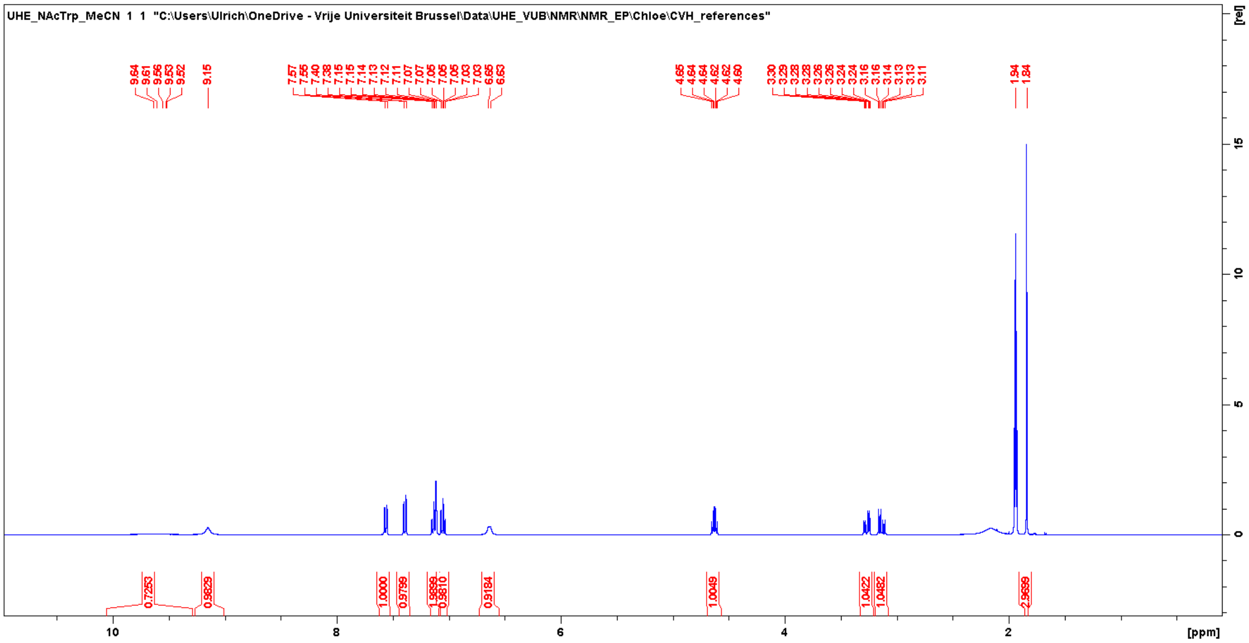


#### APT NMR (101 MHz, MeCN-$d_3$)

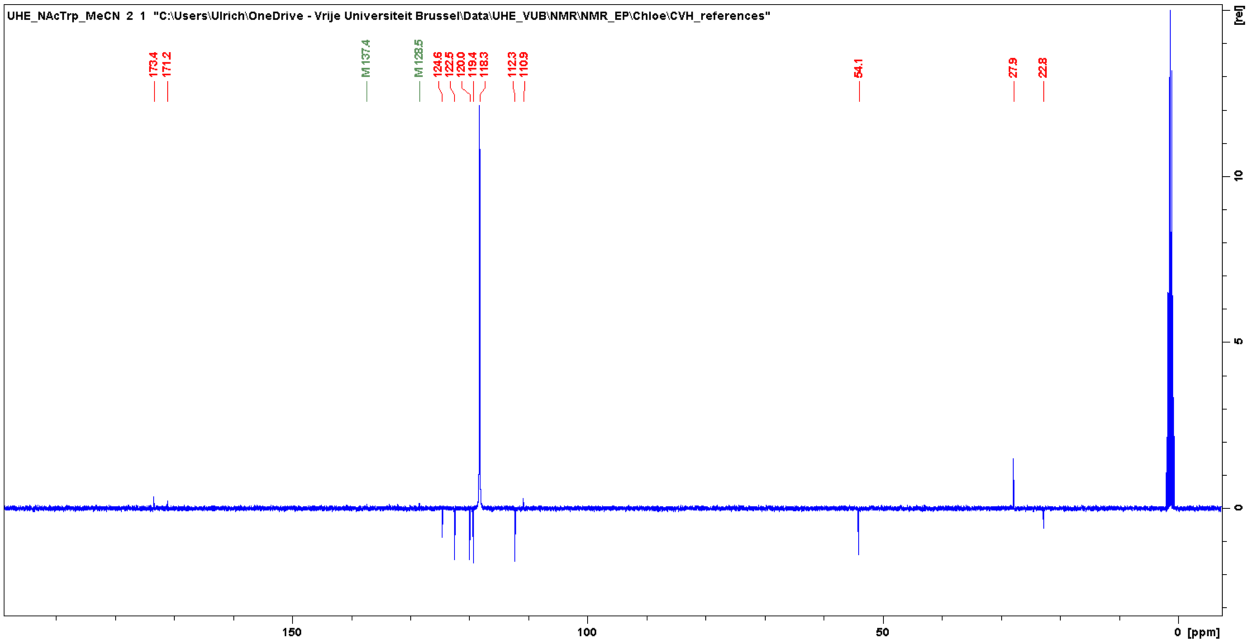

#### *N*-Acetyltryptophane (*H. volcani* extract)

$^1$H NMR (800 MHz, MeCN-$d_3$)

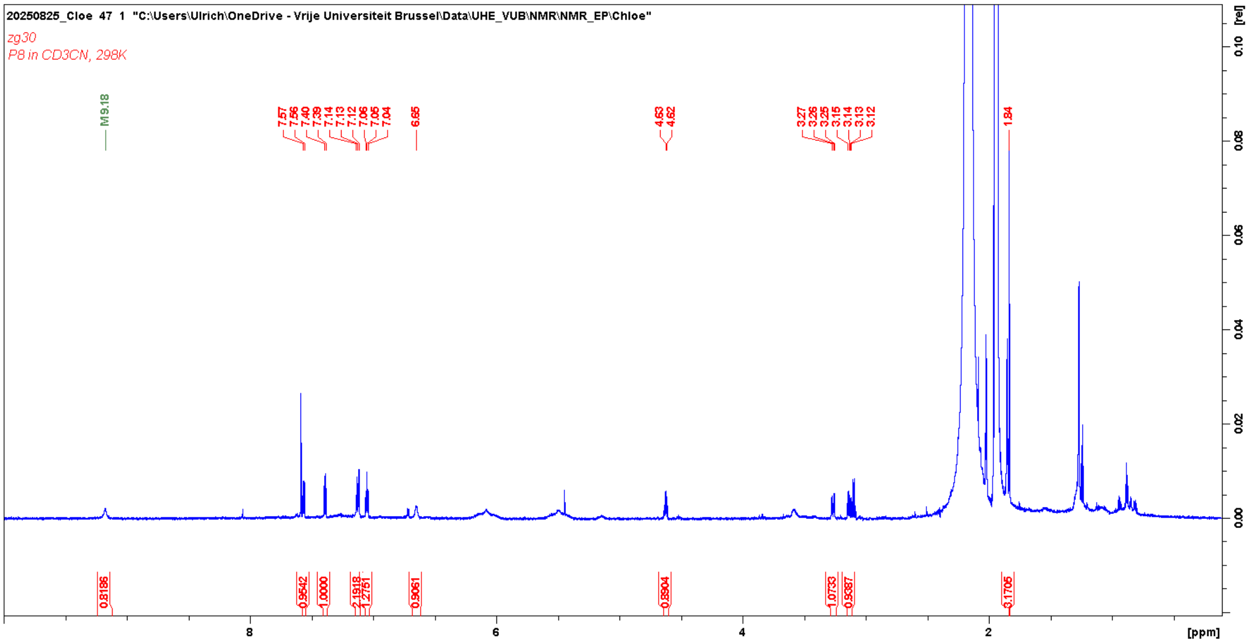

MS-Spectrum (ESI negative, LC-MS)

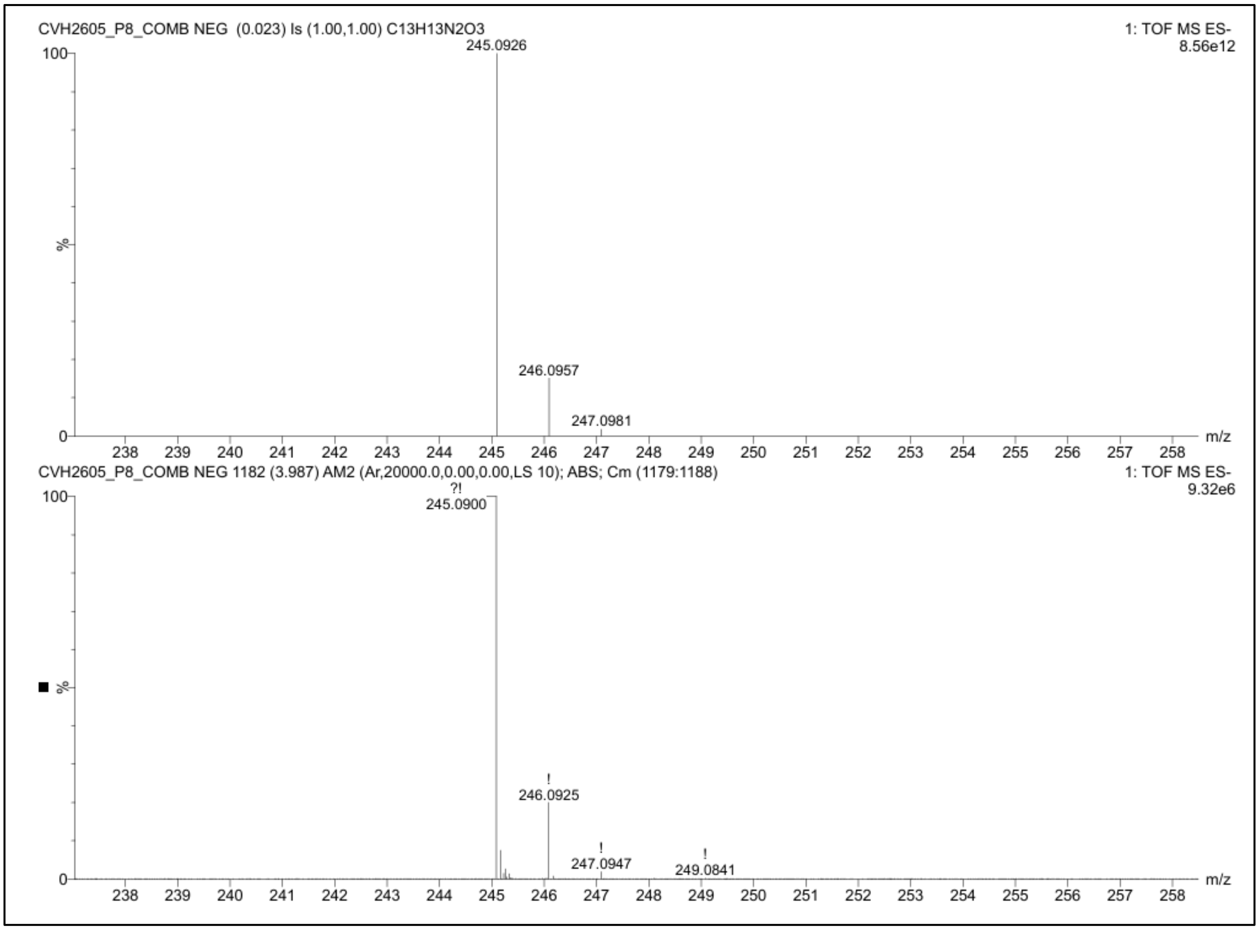

### Phenylacetic acid (commercial reference)

$^1H$ NMR (400 MHz, DMSO-$d_6$)

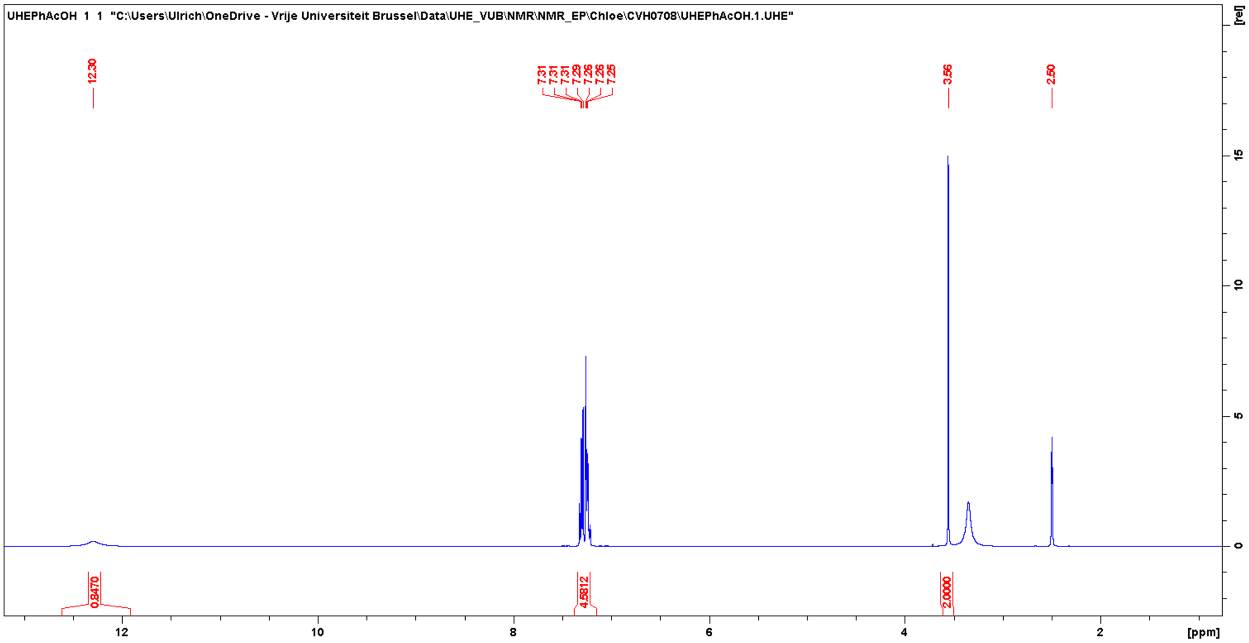


APT NMR (101 MHz, DMSO-$d_6$)

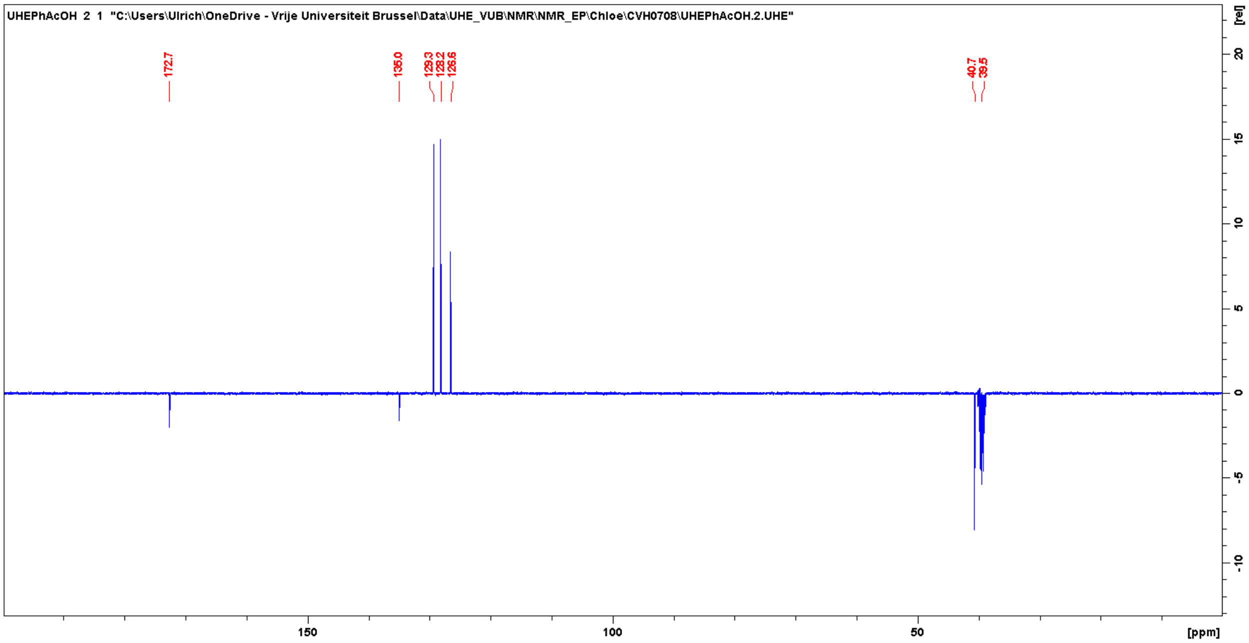

### Phenylacetic acid (*H. volcani* extract)

#### $^1H$ NMR (400 MHz, DMSO-$d_6$)

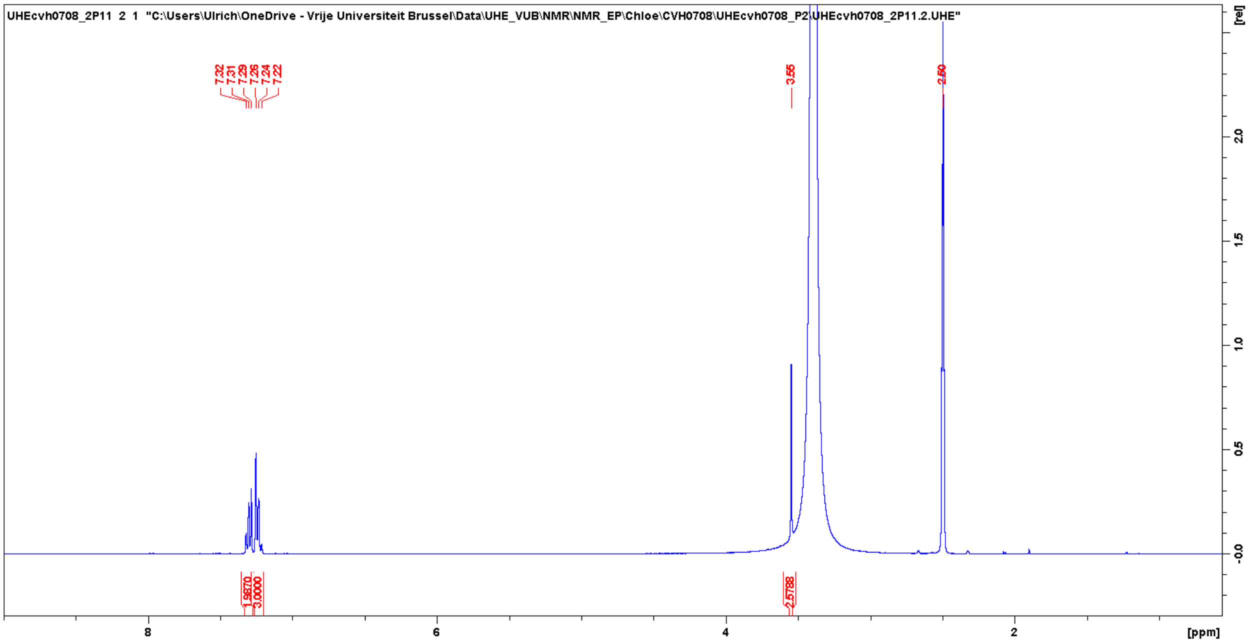


#### APT NMR (101 MHz, DMSO-$d_6$)

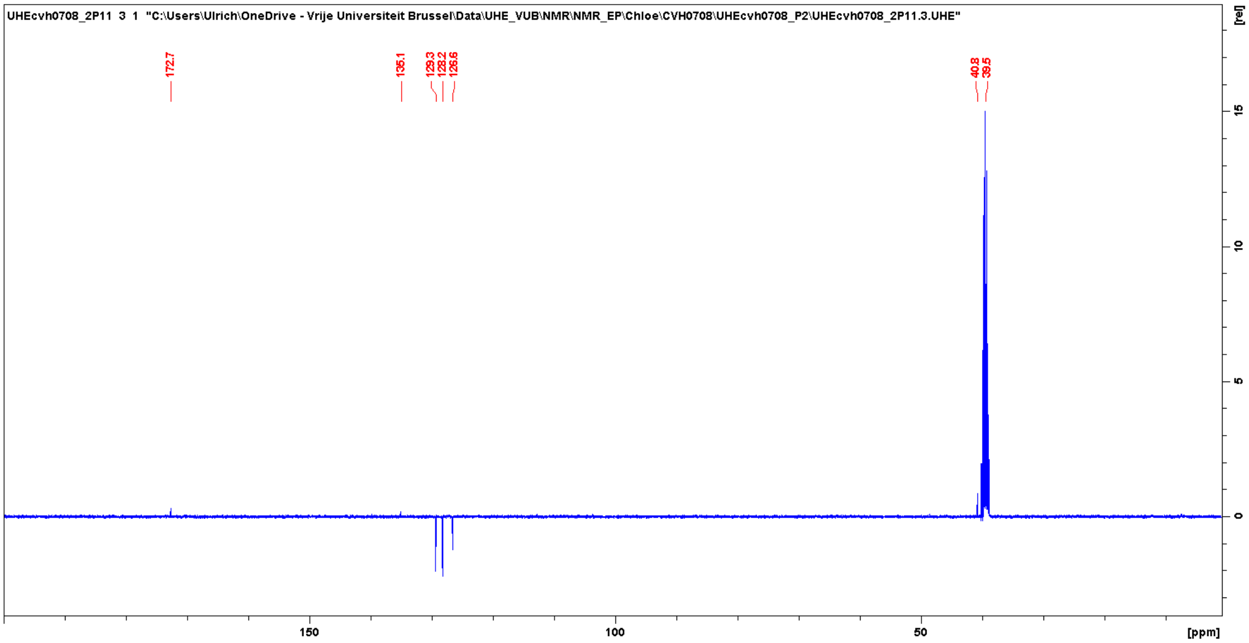

### MS-Spectrum (ESI negative, LC-MS)

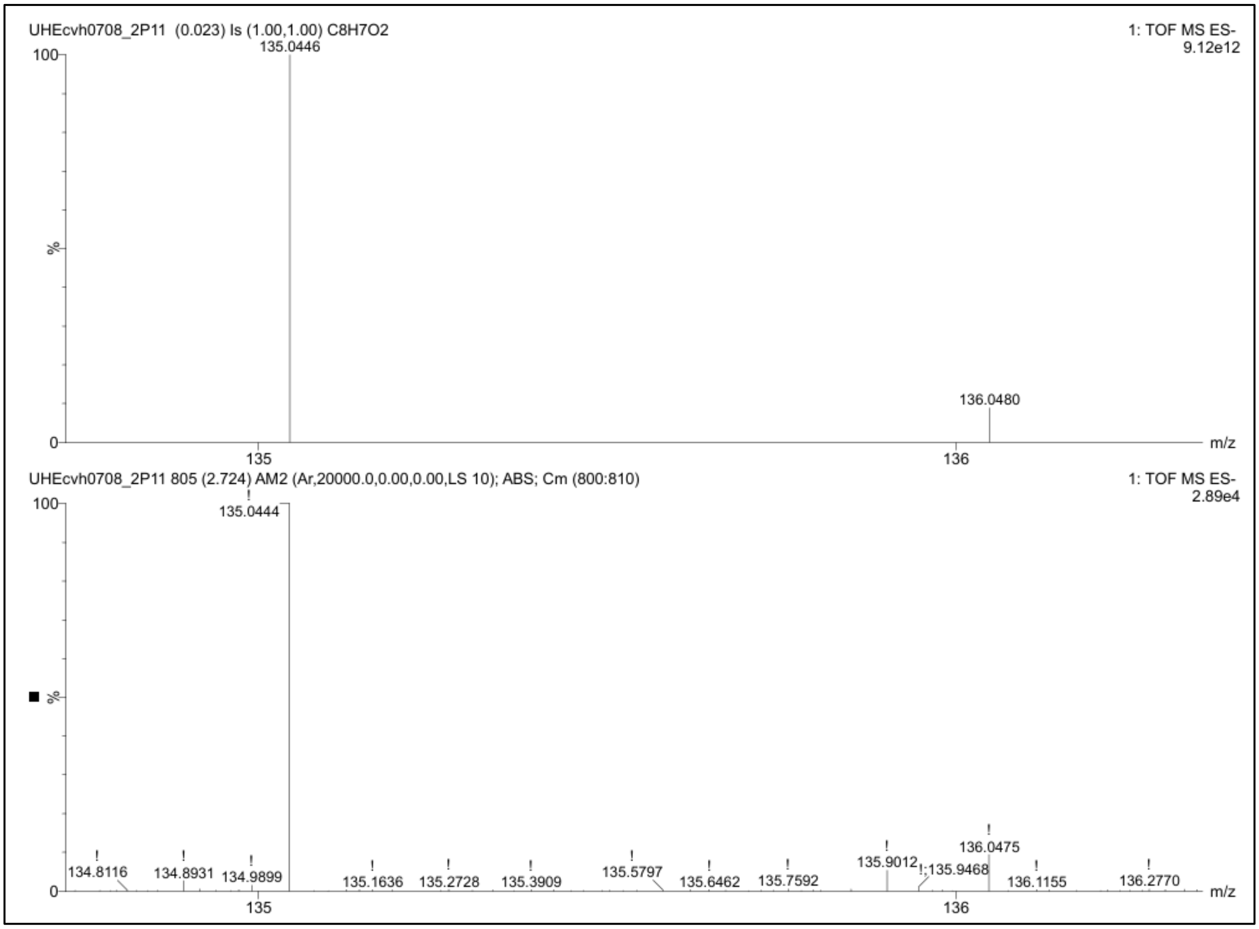

### 3. SUPPLEMENTARY FIGURES:

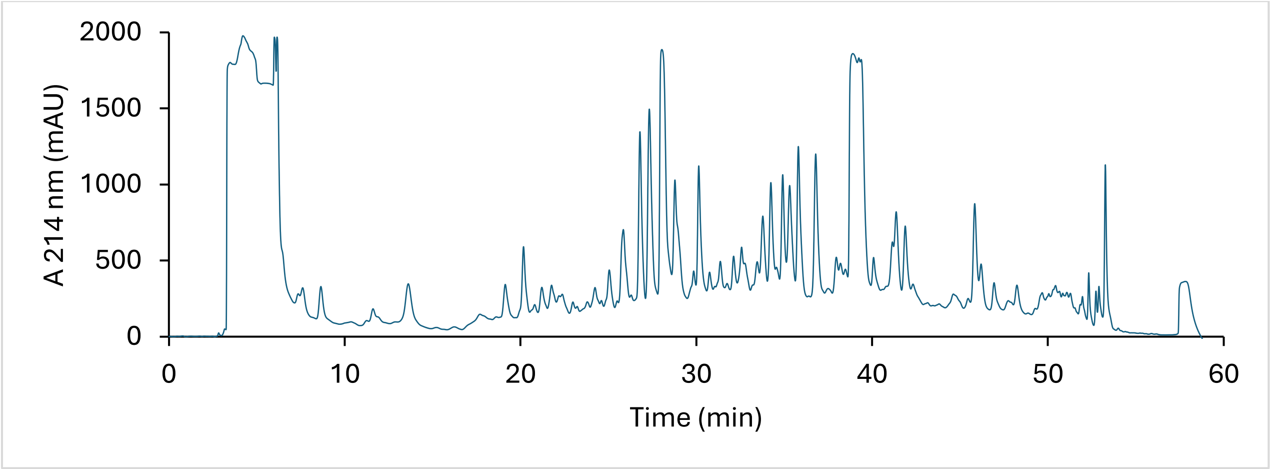


**Supplementary Figure S1:** Full semi-preparative chromatogram *H. volcanii* H26 crude extract.

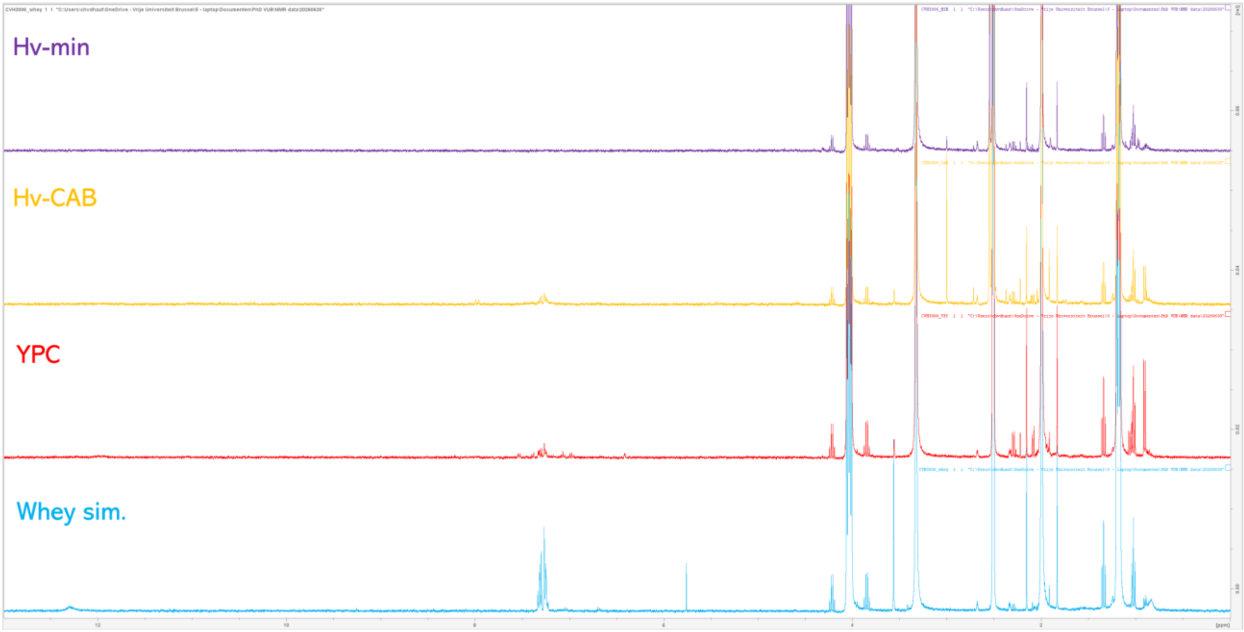


**Supplementary Figure S2:** Full $^1H$-NMR spectra of the crude extracts. Focus on the aromatic region is presented in Figure 2B.

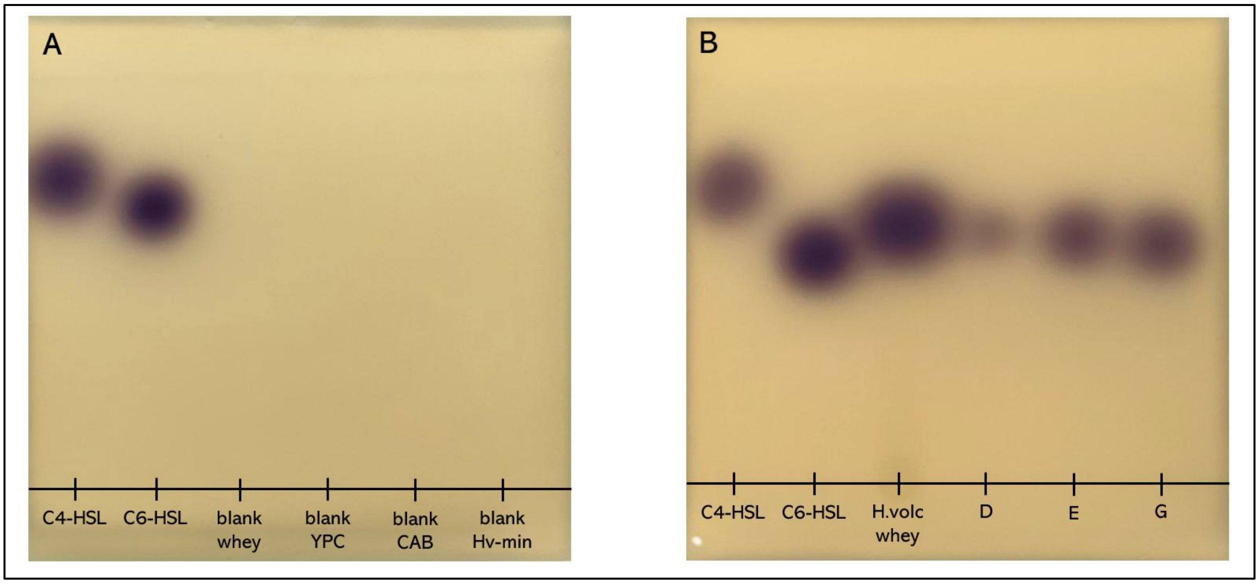


**Supplementary Figure S3:** Additional TLC biosensor assays. **A:** Assessment of blank crude extracts of the whey-simulation, YPC, Hv-CAB, and Hv-min media, alongside positive controls of C4-HSL and C6-HSL. **B:** Assessment of the fractions showing activity in the biosensor spot assay, alongside H. volcanii whey crude extract and positive controls of C4-HSL and C6-HSL.

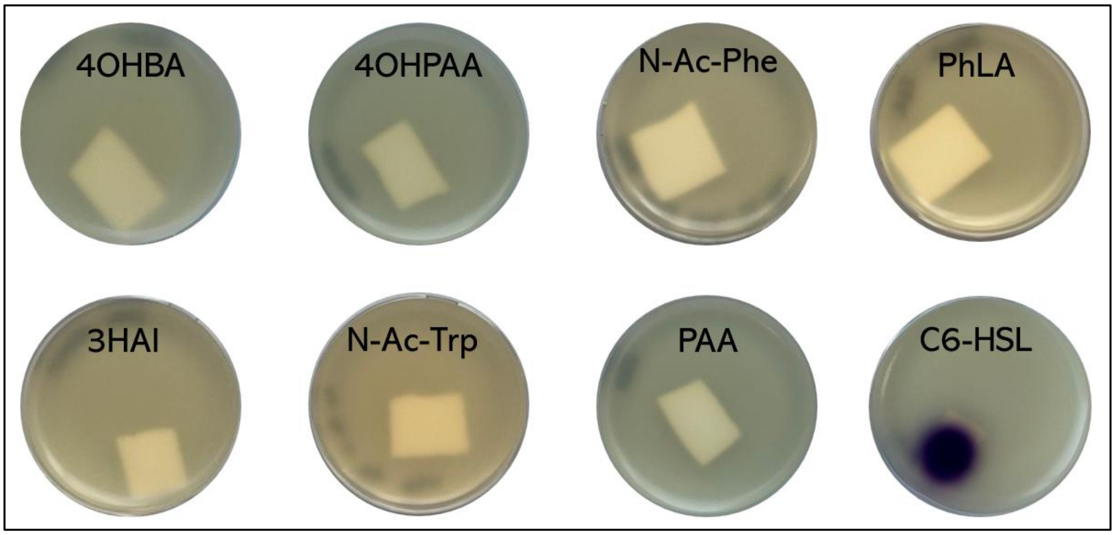


**Supplementary Figure S4:** Biosensor spot assay on synthetic controls of the identified molecules.

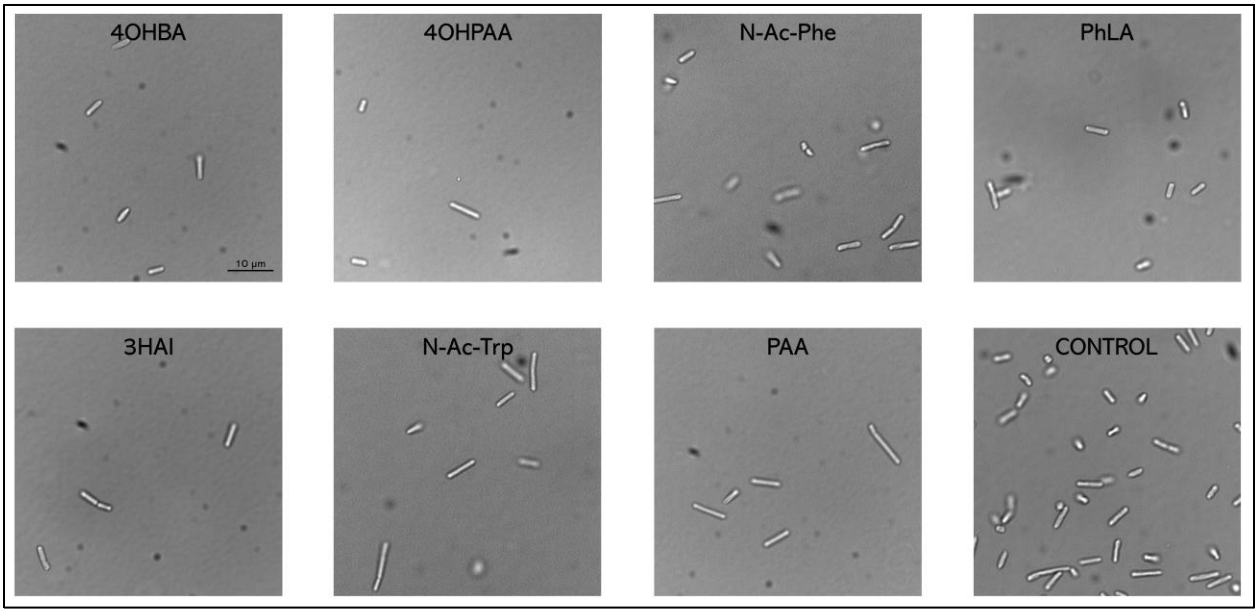


**Supplementary Figure S5:** Cell shape in early exponential phase upon addition of the identified compounds, alongside a control without addition.

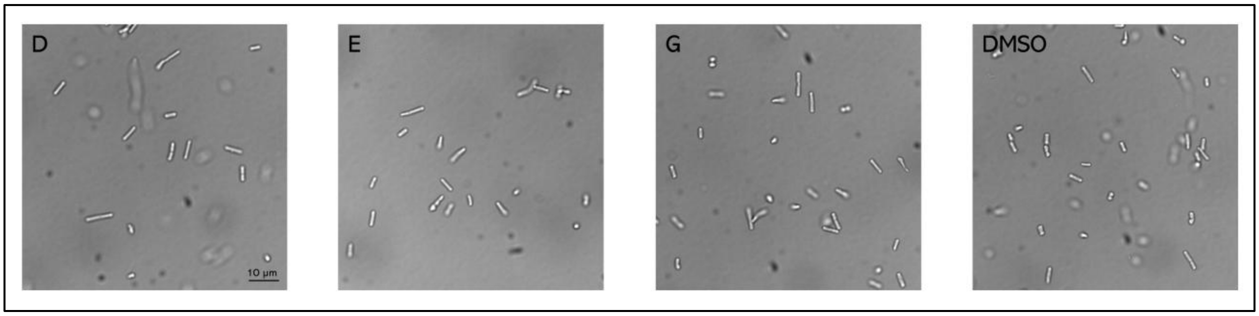


**Supplementary Figure S6:** Cell shape in early exponential phase upon addition of the biosensor-active fractions, alongside a control with the addition of DMSO.

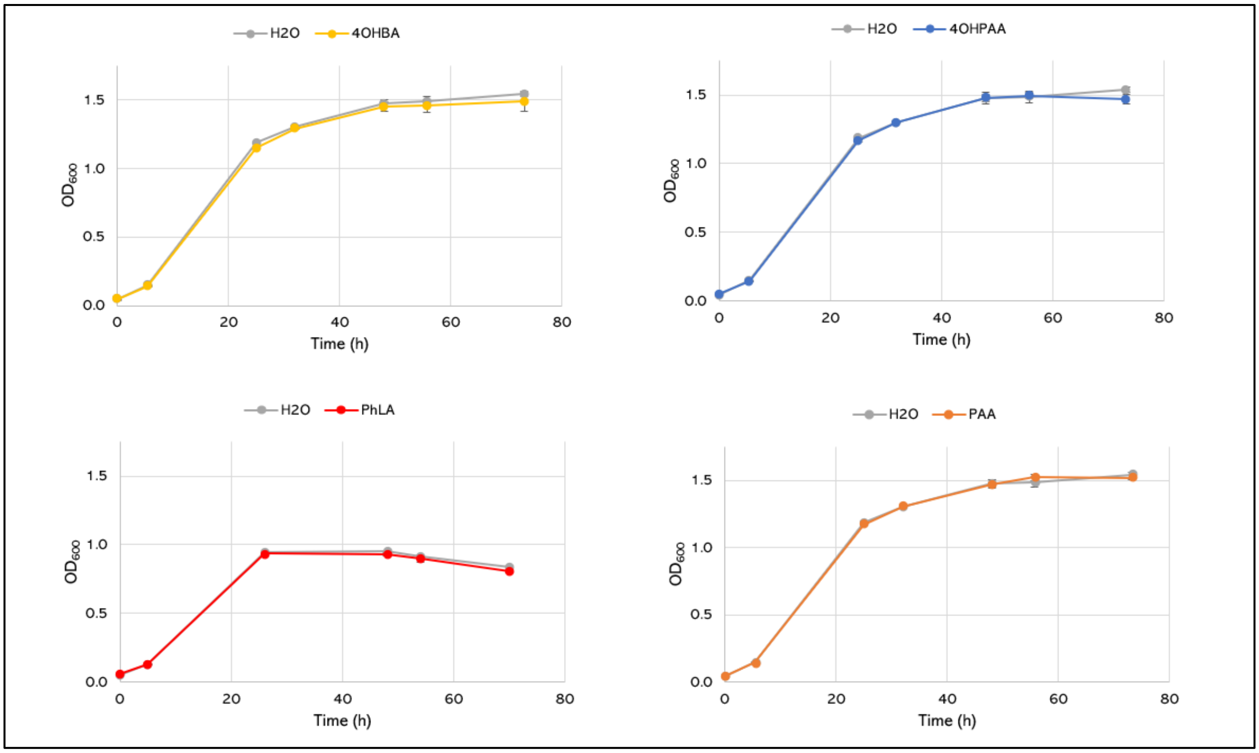


**Supplementary Figure S7:** Effect of 4OHBA, 4OHPAA, PhLA, and PAA (in $H_2O$) on growth of *H. volcanii*, alongside a control with the addition of $H_2O$. Values represent the average of three biological replicates and error bars represent the standard deviation. The PhLA growth curve and its corresponding $H_2O$ control were measured separately using *H. volcanii* from a different stock plate, resulting in a slightly different curve shape. Comparisons should therefore be restricted to each addition and its corresponding $H_2O$ control, as shown in the respective quadrants.

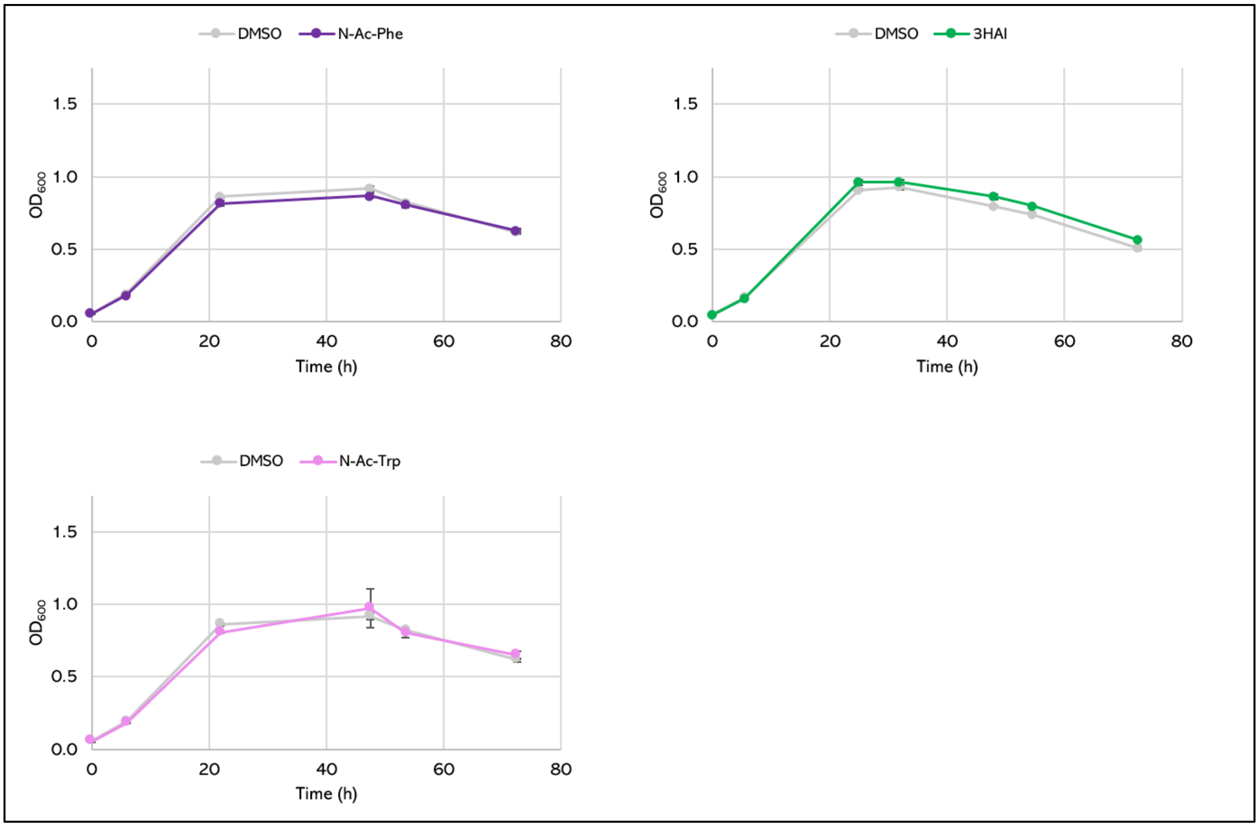


**Supplementary Figure S8:** Effect of N-Ac-Phe, 3HAI, and N-Ac-Trp (in DMSO) on growth of *H. volcanii*, alongside a control with the addition of DMSO. Values represent the average of three biological replicates and error bars represent the standard deviation. The 3HAI growth curve and its corresponding DMSO control were measured separately using *H. volcanii* from a different stock plate, resulting in a slightly different curve shape. Comparisons should therefore be restricted to each addition and its corresponding DMSO control, as shown in the respective quadrants.

### 4. SUPPLEMENTARY TABLES (separate Excel file):

**Supplementary Table S1:** List of the genes monitored by RT-qPCR with their respective primer sequences (forward F and reverse R) sequences and amplification efficiencies (E).

**Supplementary Table S2:** Growth modeling parameters for all biological replicates.

**Supplementary Table S3:** GC-EI-MS NIST26 library search report for the *H. volcanii* whey-simulation crude extract

**Supplementary Table S4:** Overview of differentially expressed genes in all RNA-sequencing experiments

**Supplementary Table S5:** Detailed results of RNA-sequencing experiment 4OHBA vs water.

**Supplementary Table S6:** Detailed results of RNA-sequencing experiment 4OHPAA vs water.

**Supplementary Table S7:** Detailed results of RNA-sequencing experiment PAA vs water.

**Supplementary Table S8:** Detailed results of RNA-sequencing experiment 3HAI vs DMSO.

**Supplementary Table S9:** Bioinformatic search for PAA genes: BLASTp results of *E. coli* K12 query PAA genes against *H. volcanii* DS2 (results obtained on August 11, 2026 using BLASTP version 2.17.0+).

**Supplementary Table S10:** Bioinformatic search for PAA genes: EMBOSS Water local PSA of E. coli K12 query PAA genes and the corresponding BLASTp hits in *H. volcanii* DS2 (results obtained on August 11, 2026 using the EMBL-EBI Job Dispatcher).

**Supplementary Table S11**: Bioinformatic search for PAA genes: choice of the best *H. volcanii* candidates.
